# deepSTRF: an open-source framework for modeling auditory neural responses across datasets and species

**DOI:** 10.64898/2026.12.28.776977

**Authors:** Ulysse Rançon, Kristian Gjorgjieski, Fabian Sinz, Benoit R. Cottereau, Timothée Masquelier

**Affiliations:** Institute for Computer Science, University of Göttingen, Germany; Campus Institute for Data Science, Göttingen, Germany; German Primate Center, Göttingen, Germany; EKFZ for Optogenetic Therapies, UMG, Göttingen, Germany; Université de Toulouse, CNRS, CerCo, France; IPAL, CNRS IRL 2955 Singapore, Singapore

**Keywords:** neuroAI, auditory system, encoding / decoding models, systems identification, deep learning, benchmark, open-source software

## Abstract

The auditory system transforms complex acoustic signals into neural representations that support sound recognition, speech comprehension and environmental awareness. Understanding these representations is a central challenge in neuroscience. Encoding models, which predict neural responses from acoustic stimuli, provide a powerful framework for investigating the computations underlying auditory processing. However, progress in this field is currently slowed down by the fragmentation of electrophysiological datasets and the lack of standardized tools to compare models across experiments, brain areas and species. We present deepSTRF, an open-source PyTorch library that unifies auditory datasets, encoding/decoding models and evaluation metrics through a common interface. It currently integrates 13 public datasets from six species, spanning extracellular spiking, intracellular recordings and two-photon calcium imaging. It also includes reference architectures ranging from classical STRFs to convolutional, recurrent, Transformer and state-space networks, alongside pretrained models to facilitate reproducibility and comparison of published work from several groups. By enabling consistent evaluation across datasets and species, deepSTRF provides a shared platform for auditory neuroscience and machine learning research. Finally, we show that deepSTRF allows joint model training across datasets, paving the way to the development of auditory foundation models, which can be used to investigate the computational principles of neural sound processing.

## Introduction

Understanding how the brain processes sensory information to construct meaningful representations of the external world is a fundamental challenge in neuroscience. Sensory neurons transform complex, dynamic stimuli into patterns of neural activity that ultimately support perception and behavior. Characterizing neuronal responses through receptive fields (RFs) and tuning properties has been remarkably productive in revealing how sensory information is encoded across neural populations. However, similar response properties can emerge from fundamentally different models and computational principles, including sparse coding (1), predictive coding (2, 3), spike-timing-dependent plasticity (4), or temporal prediction (5). Consequently, reproducing these qualitative response properties is not sufficient to distinguish between competing computational accounts. A complementary and more demanding criterion is predictive performance: a model that captures the computations underlying a neural population should accurately predict its responses to natural stimuli that were not used during model fitting. This system-identification approach has a long history in auditory neuroscience, evolving from the spectro-temporal receptive field (STRF) and its linear-nonlinear (LN) extensions (6) to the deep neural networks that increasingly define the current state-of-the-art (7–10).

Progress in this area is constrained less by a lack of modeling approaches than by the fragmented state of available data and software tools. Auditory recordings are scattered across laboratories, species, brain areas and behavioral states, with each dataset stored in its own format and processed through lab-specific pipelines. Even the metrics used to evaluate model predictions vary across studies, with several competing conventions for noise-corrected correlation in common use (11–13). Consequently, studies modeling single-neuron activity have traditionally relied on individual, newly acquired datasets and compared novel models primarily against linear (L) or linear-nonlinear (LN) baselines. However, a model that performs best on one dataset may not do so on another, implying that single-dataset comparisons cannot reliably establish which model architectures generalize best across neuronal populations, brain areas and behavioral states. This fragmentation also perpetuates a broader gap in data reuse: recordings that are costly and ethically demanding to acquire are often analyzed only once, with their full scientific value remaining untapped (for example, of the 150 datasets hosted by CRCNS, 122 have no documented instance of reuse(14)). A unified resource that allows models to be evaluated across multiple datasets using consistent data-handling and evaluation pipelines could therefore help close this gap and unlock the scientific value of existing recordings.

Several initiatives have sought to facilitate such comparisons, although most have focused on vision. For instance, Brain-Score (15) ranks models, mostly trained for a visual task such as object recognition, by how well their internal activations map onto recordings from the macaque visual cortex and onto behavior. The Algonauts Project (16) challenges participants to predict human brain responses, mostly measured with fMRI. The Sensorium competitions (17) take a different approach, training models directly on the responses of thousands of individual neurons recorded simultaneously through large-scale imaging. However, they remain focused on a single system: the mouse primary visual cortex. More closely aligned with our objective, the `openretina` project brings together retinal datasets and models from multiple species within a shared framework (18), but is similarly restricted to the visual system. The earlier Neural Prediction Challenge addressed auditory encoding, but this initiative has since been discontinued^1^. On the software side, the most closely related tool is NEMS (19), which fits encoding models, including convolutional architectures, to single- and multi-unit auditory recordings, supports joint population-level fitting, and reports noise-corrected accuracy. However, NEMS is built on TensorFlow rather than the PyTorch ecosystem now widely adopted in deep-learning research. More fundamentally, its design centers on model fitting and study-specific datasets rather than providing an integrated collection of standardized datasets spanning multiple species and recording modalities. Complementary toolkits such as naplib (20), Eelbrain (21), and MNE-Python (22) provide mature pipelines for linear (spectro-)temporal receptive fields on continuous M/EEG and ECoG rather than deep single-unit encoding. Consequently, auditory neuroscience still lacks an integrated, deep-learning-native library that combines a large collection of single-neuron datasets within a common interface, a diverse zoo of modern encoding models, and standardized evaluation metrics, including noise-corrected measures of predictive performance.

To address this gap, we present `deepSTRF`, a community-oriented PyTorch (23) library that unifies datasets, models, and metrics for auditory neural encoding and decoding behind a single, easy-to-use interface. `deepSTRF` currently bundles thirteen publicly available datasets spanning six species (single/multi unit encoding: ferret, zebra finch, mouse, rat, squirrel monkey; decoding: budgerigar), plus a human scalp-EEG dataset as a proof of compatibility, including recent large-scale recordings (24), and recording modalities from single- and multi-unit spiking to intracellular potentials and two-photon calcium imaging. To the best of our knowledge, this constitutes the largest curated collection of pre-processed, single-unit auditory neural recordings. Through a common interface, the same model can be trained and evaluated across datasets, brain areas, and species without modification. This is made possible by handling the irregular structure of real-world experiments, in which stimulus durations and repetition counts vary, and different neurons may be exposed to different subsets of stimuli. `deepSTRF` manages these variations transparently and supports joint fitting of entire neural populations on a GPU. Beyond its dataset collection, the library provides a zoo of reference encoding models, ranging from linear and linear-nonlinear STRFs to convolutional, Transformer, recurrent, and state-space networks (25, 26). These models can be combined with learnable adaptation mechanisms and waveform-based front-ends within a common, interchangeable framework. Experimenters can also readily integrate their own recordings using the provided dataset class and train any model from the zoo on their data, or leverage a pretrained model by fitting only the readout layers to their neuronal responses. Finally, a shared suite of noise-corrected evaluation metrics ensures that model performance can be compared consistently across datasets. The library is openly released, pip-installable, documented, and distributes pretrained checkpoints that can be reloaded in a few lines, so that published models can be reproduced and built upon. By bringing together datasets, models, and evaluation tools, `deepSTRF` aims to make state-of-the-art neural response modeling more accessible to neuroscientists without extensive machine-learning expertise, while offering machine-learning researchers a clearly defined challenge: predicting auditory neural responses. In doing so, it seeks to foster stronger interactions between these two communities.

In this paper, we first provide an overview of the structure and organization of our library, `deepSTRF`. In particular, we describe how the library fits within the broader software ecosystem and illustrate the simplicity of its usage through short code snippets, which provide a glimpse of the more extensive documentation available online^2^. We then present a neural prediction benchmark across all single-unit datasets, extending the work of Rançon et al. (9). Deep networks consistently outperform STRFs, but no single architecture performs best across all datasets, highlighting the importance of evaluating new models on multiple datasets rather than relying on a single benchmark. Next, we study how predictive performance scales with data and model size. Finally, we further showcase the library with studies that can only be carried out *in silico* on multiple datasets at a time: one within a species (ferrets) using the core-readout paradigm (7, 27), and one across species (mice and zebra finches) using Representational Similarity Analysis (RSA, (28)) as our primary tool. Finally, we show that the same datasets, models and training tools also serve neural decoding, by reconstructing the vocalizations of budgerigars from the activity of their vocal-motor cortex.

## Library structure

Predicting auditory neural responses, or auditory neural *encoding*, means learning a function that maps a sound to the responses it evokes in a population of neurons, recorded together or in separate sessions (Fig. 1A). A computational model receives the same stimuli in the form of a spectrogram or as a waveform, and predicts the elicited responses of each neuron over time. `deepSTRF` accordingly provides three components: datasets that pair sounds with recorded responses, models that predict the responses from the sounds, and metrics that evaluate these predictions. This section can be viewed as a condensed version of the online documentation.

**Fig. 1.**
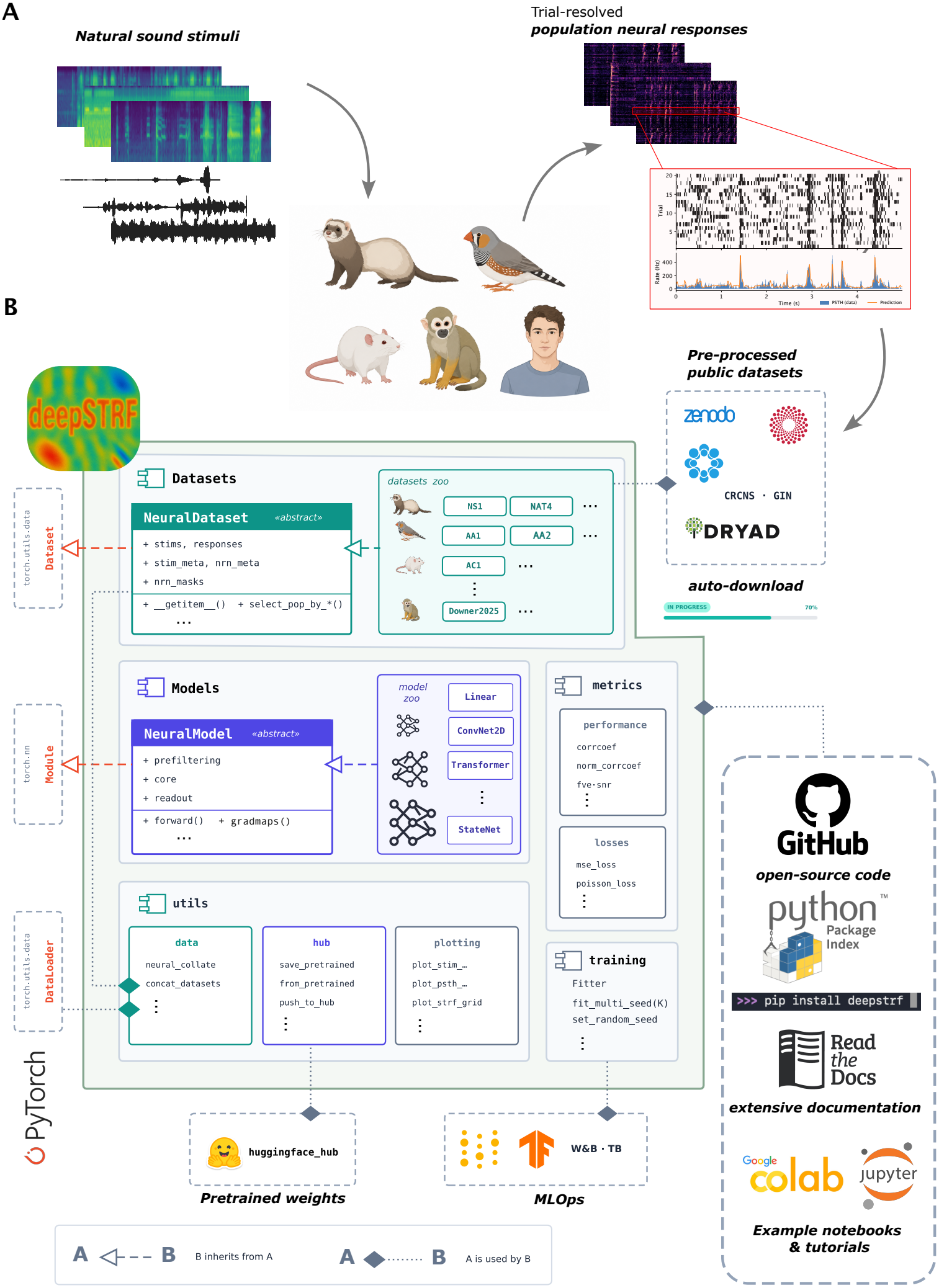
The deepSTRF ecosystem. *Best viewed on a monitor*. ***A***. Natural sounds are presented to animals while the responses of neuronal populations are recorded, and datasets are stored on public online repositories, from which they can be downloaded automatically in a fast and reproducible manner. ***B***. Datasets and models derive from two abstract classes, `NeuralDataset` and `NeuralModel`, which extend the PyTorch `Dataset` and `Module` classes, and from which the datasets and models of the zoo derive in turn. The `metrics`, `training` and `utils` modules sit at the same level and connect the library to further external resources, such as the Hugging Face Hub for pretrained weights or Weights & Biases / TensorBoard for logging. The library is developed on GitHub, installed from the Python Package Index (`pip`), and documented on Read the Docs, with tutorial notebooks that run in Google Colab. Arrows follow the UML convention: hollow triangle, B inherits from A; diamond, A is used by B.

### Software ecosystem and related tools

`deepSTRF` is written in PyTorch (23), uses its common hardware backends (CPU, GPU, MPS), and is distributed through standard open-source channels (Fig. 1B). It is installed from the Python Package Index (i.e., `pip install deepSTRF`) and developed openly on GitHub under the GNU General Public License v3+, where a test suite runs on every update through continuous integration. To facilitate adoption, the library is accompanied by extensive documentation hosted on Read the Docs, including several tutorial notebooks that can be run directly in Google Colab without requiring a local installation. Pretrained models are also shared with their weights on the Hugging Face Hub^3^, and training runs can be logged to Weights & Biases or TensorBoard.

Table 1 compares `deepSTRF` with existing toolkits for developing encoding models in audio. The “historical” STRFPak and STRFlab MATLAB toolboxes from the Theunissen and Gallant laboratories were last released in 2008 and 2010, and estimated linear STRFs from the responses of single neurons with the methods of Theunissen et al. (29). Since then, other libraries such as MNE-Python (22), Eelbrain (21) and naplib (20) have focused on estimating linear (spectro-)temporal receptive fields from continuous M/EEG and ECoG. Among these, NEMS (7, 19) is arguably the closest to our approach. It supports the fitting of deep convolutional neural networks to single- and multi-unit recordings, with SciPy and TensorFlow backends. `deepSTRF` addresses several of these limitations by introducing additional model architectures, including recurrent networks, state-space sequence models (25, 26), and Transformers, as well as raw-waveform audio front ends and a large collection of datasets from different species in a common format. Importantly, unlike previous tools, it accommodates stimuli of different durations, varying numbers of repetitions, and neurons that were not exposed to every stimulus. This flexibility makes it possible to pool datasets across different studies, unlocking unique types of analyzes *in silico*.

**Table 1.**
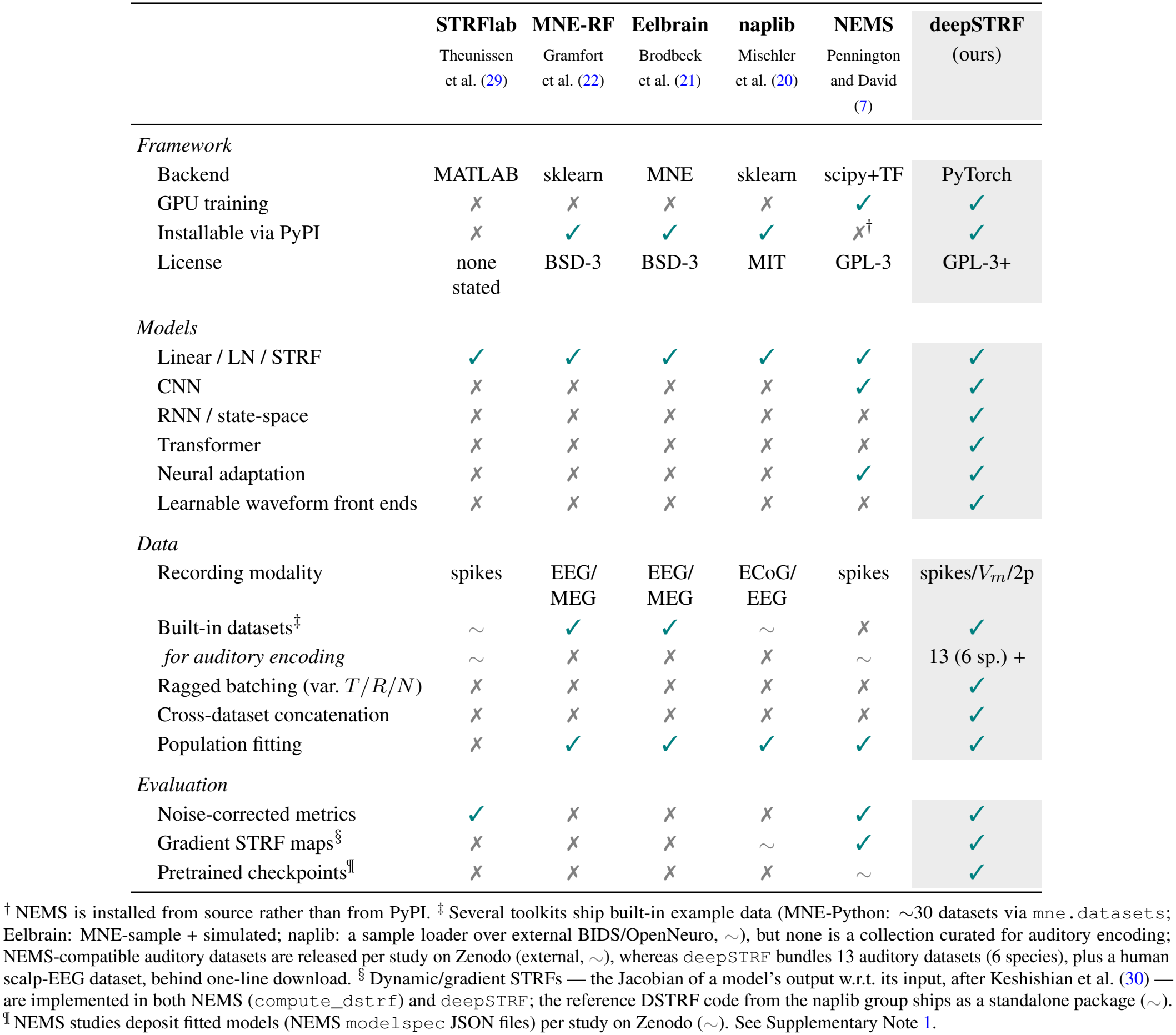
deepSTRF in the landscape of neural-encoding toolkits. ✓ full support, ~ partial / indirect support, ✗ none. The table is a map of complementary coverage, not a ranking: gaps reflect each package’s natural specialization. All facts observed from public repositories and documentation, November 2026; per-cell sources in Supplementary Note 1.

|  | **STRFlab** | **MNE-RF** | **Eelbrain** | **naplib** | **NEMS** | **deepSTRF** |
|  | Theunissen et al. (29) | Gramfort et al. (22) | Brodbeck et al. (21) | Mischler et al. (20) | Pennington and David (7) | (ours) |
|---|---|---|---|---|---|---|
| *Framework* |  |  |  |  |  |  |
| Backend | MATLAB | sklearn | MNE | sklearn | scipy+TF | PyTorch |
| GPU training | ✗ | ✗ | ✗ | ✗ | ✓ | ✓ |
| Installable via PyPI | ✗ | ✓ | ✓ | ✓ | ✗<sup>†</sup> | ✓ |
| License | none stated | BSD-3 | BSD-3 | MIT | GPL-3 | GPL-3+ |
| *Models* |  |  |  |  |  |  |
| Linear / LN / STRF | ✓ | ✓ | ✓ | ✓ | ✓ | ✓ |
| CNN | ✗ | ✗ | ✗ | ✗ | ✓ | ✓ |
| RNN / state-space | ✗ | ✗ | ✗ | ✗ | ✗ | ✓ |
| Transformer | ✗ | ✗ | ✗ | ✗ | ✗ | ✓ |
| Neural adaptation | ✗ | ✗ | ✗ | ✗ | ✓ | ✓ |
| Learnable waveform front ends | ✗ | ✗ | ✗ | ✗ | ✗ | ✓ |
| *Data* |  |  |  |  |  |  |
| Recording modality | spikes | EEG/MEG | EEG/MEG | ECoG/EEG | spikes | spikes/*V<sub>m</sub>*/2p |
| Built-in datasets<sup>‡</sup> | ∼ | ✓ | ✓ | ∼ | ✗ | ✓ |
| *for auditory encoding* | ∼ | ✗ | ✗ | ✗ | ∼ | 13 (6 sp.) + |
| Ragged batching (var. *T*/*R*/*N*) | ✗ | ✗ | ✗ | ✗ | ✗ | ✓ |
| Cross-dataset concatenation | ✗ | ✗ | ✗ | ✗ | ✗ | ✓ |
| Population fitting | ✗ | ✓ | ✓ | ✓ | ✓ | ✓ |
| *Evaluation* |  |  |  |  |  |  |
| Noise-corrected metrics | ✓ | ✗ | ✗ | ✗ | ✓ | ✓ |
| Gradient STRF maps<sup>§</sup> | ✗ | ✗ | ✗ | ∼ | ✓ | ✓ |
| Pretrained checkpoints<sup>¶</sup> | ✗ | ✗ | ✗ | ✗ | ∼ | ✓ |

<sup>†</sup> NEMS is installed from source rather than from PyPI. <sup>‡</sup> Several toolkits ship built-in example data (MNE-Python: ∼30 datasets via mne.datasets; Eelbrain: MNE-sample + simulated; naplib: a sample loader over external BIDS/OpenNeuro, ∼), but none is a collection curated for auditory encoding; NEMS-compatible auditory datasets are released per study on Zenodo (external, ∼), whereas deepSTRF bundles 13 auditory datasets (6 species), plus a human scalp-EEG dataset, behind one-line download. <sup>§</sup> Dynamic/gradient STRFs — the Jacobian of a model’s output w.r.t. its input, after Keshishian et al. (30) — are implemented in both NEMS (compute\_dstrf) and deepSTRF; the reference DSTRF code from the naplib group ships as a standalone package (∼). <sup>¶</sup> NEMS studies deposit fitted models (NEMS modelspec JSON files) per study on Zenodo (∼). See Supplementary Note 1.

As presented in Fig. 1, the library is organized in modules for datasets, models, metrics and training, together with utilities. Importantly, datasets and models derive from two central abstract classes, `deepSTRF.datasets.NeuralDataset` and `deepSTRF.models.NeuralModel`, which extend the `Dataset` and `nn.Module` classes of PyTorch, making them standard and familiar objects re-using the same API (e.g., `__getitem__()` or `forward()`). However, they also impose additional requirements, most notably a strict contract governing the representation of attributes and the shapes of input and output tensors. This shared format ensures interoperability and is described in more detail in the following two subsections.

### Collection and integration of datasets

The library currently provides access to thirteen publicly available datasets spanning six species and comprising extracellular and intracellular electrophysiological recordings, as well as two-photon calcium imaging, plus a human scalp-EEG dataset. The thirteen datasets are described in Table 2, which illustrates the diversity of data formats across experimental preparations.

**Table 2.**
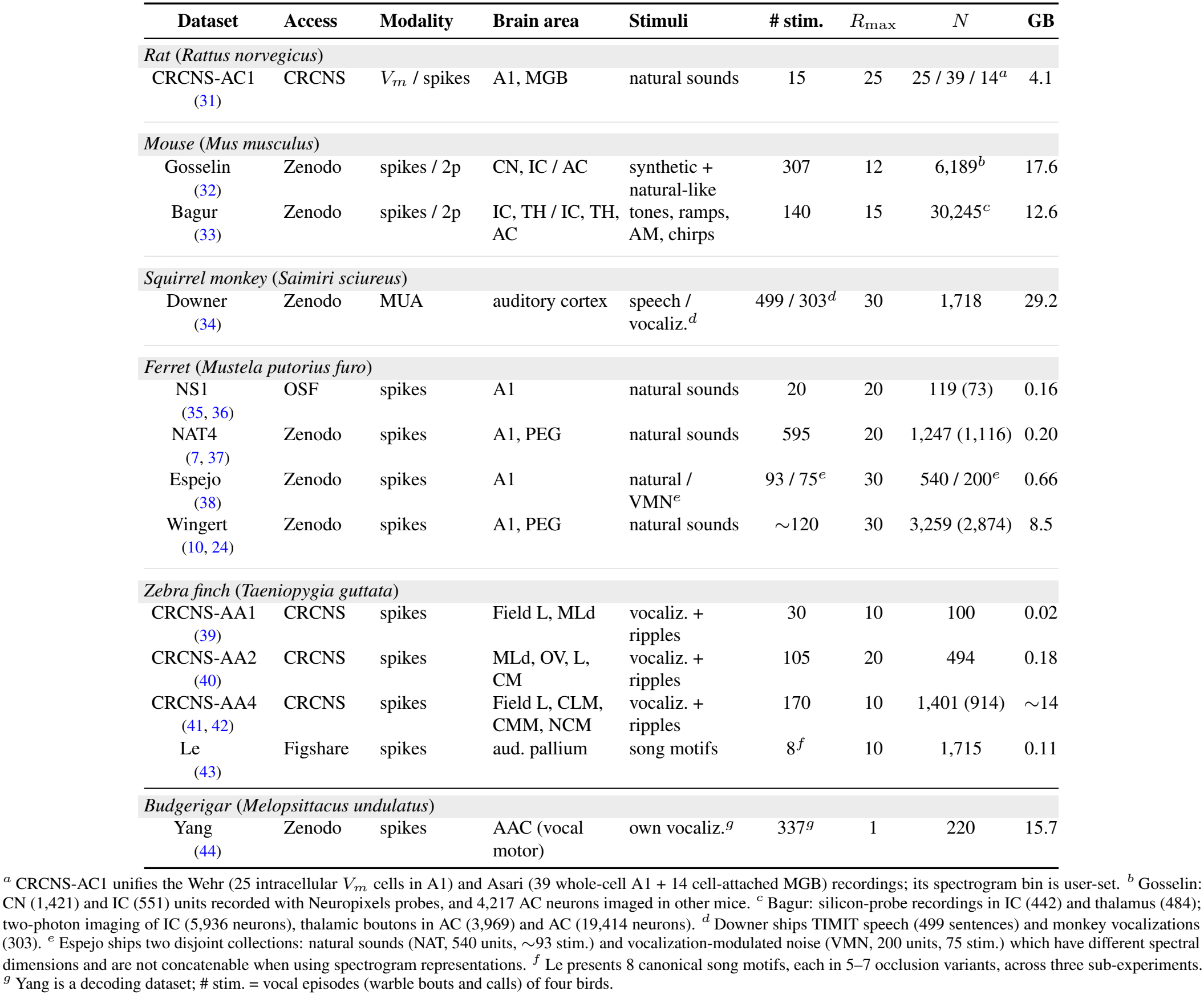
The deepSTRF auditory dataset collection. Thirteen curated datasets spanning six species, twelve of them stimulus–response datasets for encoding and one for decoding. Each row is one public release; releases made of several collections are split in the footnotes. *N* = number of recorded units or channels (official curated selection in parentheses); # stim. = unique stimuli; *R*_max_ = maximum number of repeats; GB = size of the public data release in gigabytes.

| **Dataset** | **Access** | **Modality** | **Brain area** | **Stimuli** | **# stim.** | *R*<sub>max</sub> | *N* | **GB** |
|---|---|---|---|---|---|---|---|---|
| *Rat* (*Rattus norvegicus*) |  |  |  |  |  |  |  |  |
| CRCNS-AC1<br>(31) | CRCNS | *V*<sub>*m*</sub> / spikes | A1, MGB | natural sounds | 15 | 25 | 25 / 39 / 14<sup>*a*</sup> | 4.1 |
| *Mouse* (*Mus musculus*) |  |  |  |  |  |  |  |  |
| Gosselin<br>(32) | Zenodo | spikes / 2p | CN, IC / AC | synthetic + natural-like | 307 | 12 | 6,189<sup>*b*</sup> | 17.6 |
| Bagur<br>(33) | Zenodo | spikes / 2p | IC, TH / IC, TH, AC | tones, ramps, AM, chirps | 140 | 15 | 30,245<sup>*c*</sup> | 12.6 |
| *Squirrel monkey* (*Saimiri sciureus*) |  |  |  |  |  |  |  |  |
| Downer<br>(34) | Zenodo | MUA | auditory cortex | speech / vocaliz.<sup>*d*</sup> | 499 / 303<sup>*d*</sup> | 30 | 1,718 | 29.2 |
| *Ferret* (*Mustela putorius furo*) |  |  |  |  |  |  |  |  |
| NS1<br>(35, 36) | OSF | spikes | A1 | natural sounds | 20 | 20 | 119 (73) | 0.16 |
| NAT4<br>(7, 37) | Zenodo | spikes | A1, PEG | natural sounds | 595 | 20 | 1,247 (1,116) | 0.20 |
| Espejo<br>(38) | Zenodo | spikes | A1 | natural / VMN<sup>*e*</sup> | 93 / 75<sup>*e*</sup> | 30 | 540 / 200<sup>*e*</sup> | 0.66 |
| Wingert<br>(10, 24) | Zenodo | spikes | A1, PEG | natural sounds | ∼120 | 30 | 3,259 (2,874) | 8.5 |
| *Zebra finch* (*Taeniopygia guttata*) |  |  |  |  |  |  |  |  |
| CRCNS-AA1<br>(39) | CRCNS | spikes | Field L, MLd | vocaliz. + ripples | 30 | 10 | 100 | 0.02 |
| CRCNS-AA2<br>(40) | CRCNS | spikes | MLd, OV, L, CM | vocaliz. + ripples | 105 | 20 | 494 | 0.18 |
| CRCNS-AA4<br>(41, 42) | CRCNS | spikes | Field L, CLM, CMM, NCM | vocaliz. + ripples | 170 | 10 | 1,401 (914) | ∼14 |
| Le<br>(43) | Figshare | spikes | aud. pallium | song motifs | 8<sup>*f*</sup> | 10 | 1,715 | 0.11 |
| *Budgerigar* (*Melopsittacus undulatus*) |  |  |  |  |  |  |  |  |
| Yang<br>(44) | Zenodo | spikes | AAC (vocal motor) | own vocaliz.<sup>*g*</sup> | 337<sup>*g*</sup> | 1 | 220 | 15.7 |

<sup>*a*</sup> CRCNS-AC1 unifies the Wehr (25 intracellular *V*<sub>*m*</sub> cells in A1) and Asari (39 whole-cell A1 + 14 cell-attached MGB) recordings; its spectrogram bin is user-set. <sup>*b*</sup> Gosselin: CN (1,421) and IC (551) units recorded with Neuropixels probes, and 4,217 AC neurons imaged in other mice. <sup>*c*</sup> Bagur: silicon-probe recordings in IC (442) and thalamus (484); two-photon imaging of IC (5,936 neurons), thalamic boutons in AC (3,969) and AC (19,414 neurons). <sup>*d*</sup> Downer ships TIMIT speech (499 sentences) and monkey vocalizations (303). <sup>*e*</sup> Espejo ships two disjoint collections: natural sounds (NAT, 540 units, ∼93 stim.) and vocalization-modulated noise (VMN, 200 units, 75 stim.) which have different spectral dimensions and are not concatenable when using spectrogram representations. <sup>*f*</sup> Le presents 8 canonical song motifs, each in 5–7 occlusion variants, across three sub-experiments. <sup>*g*</sup> Yang is a decoding dataset; # stim. = vocal episodes (warble bouts and calls) of four birds.

Rather than storing these datasets locally, `deepSTRF` relies on dataset-specific classes whose constructors retrieve the recordings directly from their original repositories through the APIs of the hosting platforms (e.g., OSF, Zenodo, and Figshare). The data therefore remain subject to the terms and conditions of their original releases, while datasets can be downloaded and instantiated with a single line of code, for example, `NS1Dataset(download=True)`. Access to datasets hosted on CRCNS additionally requires credentials from a free user account. Each dataset is also documented on a dedicated page, providing further details and links to the associated publication.

A new dataset class only needs to define a constructor that fetches and preprocesses the raw data based on a set of arguments that determine key aspects of downstream analyzes, such as the temporal bin size. Ultimately, these classes transform raw recordings from their original, dataset-specific representations into a common format built around four main attributes:

- a list of *S stimuli* (`self.stims`), each a tensor of shape (1, *F, T*_*s*_) for a spectrogram of *F* frequency bands and *T*_*s*_ time bins. By default, the stimuli are the spectrograms of the original study when the study specifies how they were computed, and causal log-spectrograms otherwise. Stimuli can also be represented as raw waveforms, extending the modeling possibilities to learnable audio front ends (e.g., SincNet (45)).
- a list of *S* lists of *N responses* (`self.responses`), where the entry of stimulus *s* and neuron *n* holds all the trials of that neuron to that stimulus, as a tensor of shape (*R*_*s,n*_, *T*_*s*_), with the original number of repeats *R*_*s,n*_ and the *T*_*s*_ time bins of the response.
- a metadata dictionary containing attributes for each stimulus (`self.stim_meta`). These come from the original release and may include, depending on the dataset, the stimulus category (e.g., ‘conspecific vocalization’, ‘moving ripple’). Subsets of stimuli can be selected with arbitrary conditions on these fields.
- a metadata dictionary for each neuron (`self.nrn_meta`), for example the animal, area, spike waveform template, etc. The library also computes the signal-to-noise ratio and noise ceiling for each neuron using consistent definitions across datasets, enabling uniform neuron selection even after the dataset object has been instantiated.

In practice, variability across experimental preparations means that the stimulus-by-neuron grid formed by these data is rarely complete. Stimuli may differ in duration, the number of repetitions may vary across neurons, and neurons recorded in different sessions may have been exposed to different sets of stimuli. Fig. 2A illustrates this challenge and how we address it.

**Fig. 2.**
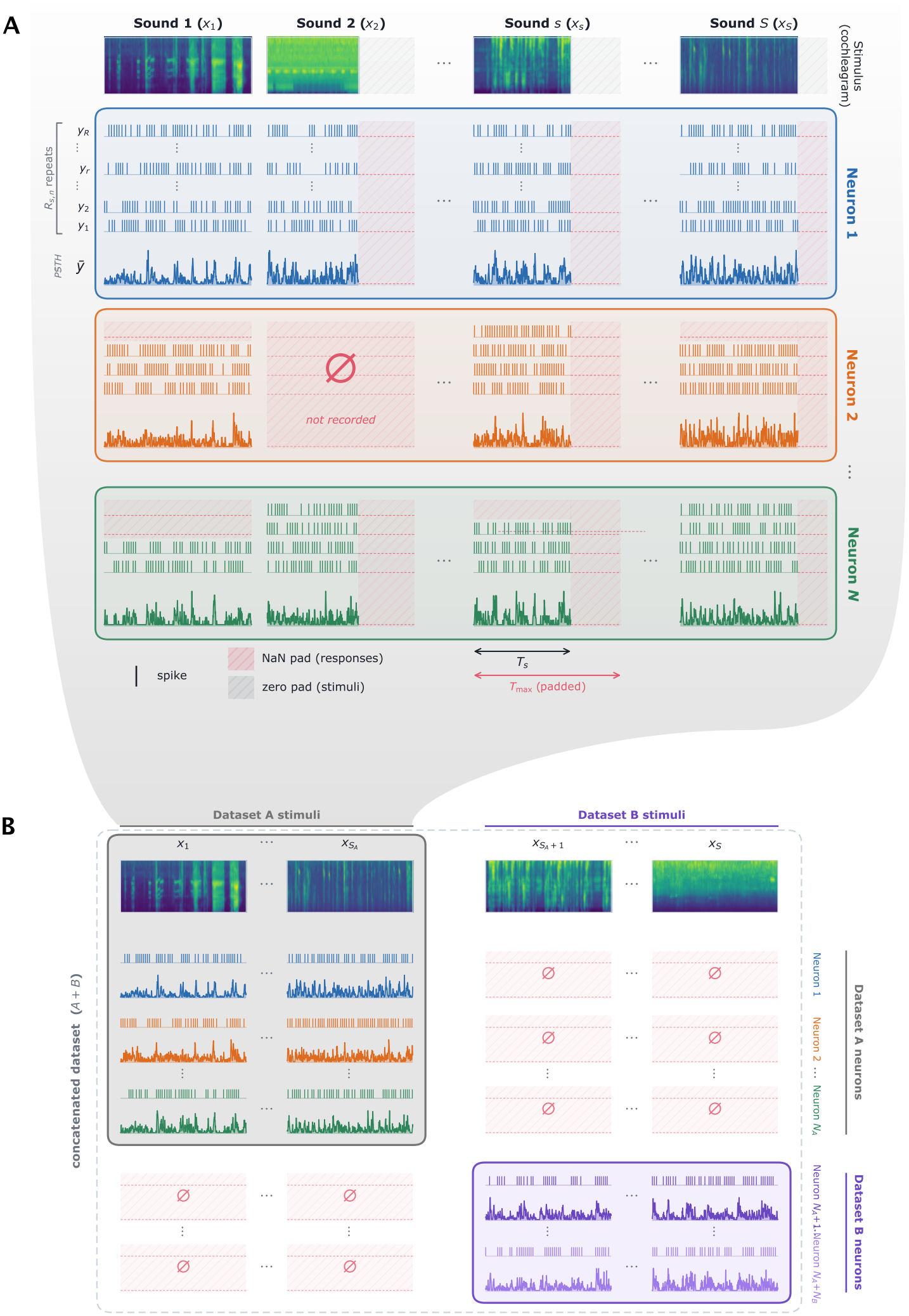
deepSTRF is built to handle complex, irregular, and ragged data structures. ***A***. Within a given stimulus-response neural dataset, all sequences might not have the same duration, in which case the shortest are padded to the maximum length in the batch. Similarly, the number of presented stimulus repeats may differ between neurons; pushed to the extreme, some neurons are not exposed to some stimuli at all (e.g., neuron *n* = 2, sound *s* = 2), in which case their response tensor contains no valid trial and is fully padded with NaN sentinels for batching. ***B***. This paradigm enables the concatenation of entire datasets together. The only requirement is that they contain mutually exclusive neurons and stimuli, which is always the case in practice for different source laboratories.

To minimize memory requirements, each missing entry is represented by a single not-a-number (NaN) value rather than by a response tensor. A PyTorch `DataLoader` iterates over stimuli, with each item containing a single stimulus and the corresponding responses from all neurons. This ensures that the model always predicts responses for the entire selected neuronal population. Batches are assembled using the library’s `deepSTRF.utils.neural_collate` collate function, which handles variable-length data on the fly, padding shorter stimuli with silence along the time dimension and the corresponding response tensors with NaNs along the repetition dimension. The resulting batch of *B* stimuli holds spectrograms of shape (*B*, 1, *F, T*), where *T* is the longest duration in the batch, and responses of shape (*B, N, R, T*), where *R* is the largest number of repeats. The losses and metrics ignore the padded bins and the missing responses.

To the best of our knowledge, `deepSTRF` is currently the only library in auditory neuroscience capable of handling and batching such irregular data structures. This capability is particularly important because it enables one of the library’s key features: the concatenation of datasets, as illustrated in Fig. 2B and implemented in `deepSTRF.utils.concat_neural_datasets`.

The function treats the stimuli and neurons from different datasets as distinct (i.e., mutually exclusive, as is always the case in practice) and combines them into a larger block-diagonal structure that retains the same data format. Combinations of neurons from one dataset with stimuli from another are represented as missing entries, just like any other missing data. In addition, stimuli and neurons retain information about their dataset of origin through a dedicated field in their respective metadata dictionaries. Note, however, that datasets can only be pooled if they share the same temporal bin duration and stimulus representation (e.g., spectrograms computed using identical parameters or waveforms sampled at the same rate).

### Models

Alongside the datasets, the library provides a large zoo of encoding models. It ranges from linear and linear-nonlinear STRFs and the network receptive field (36) to convolutional, recurrent, state-space and Transformer networks (7, 9), and a recent model of the inferior colliculus that takes the waveform as input (46). Models from previous studies were reimplemented in PyTorch, with minor adaptations to enable population-wide predictions and maximize compatibility across datasets, while preserving the overall design of the original implementations (*Model architectures*). Code snippet 1 demonstrates how simply (pretrained) models can be loaded by name in one line and fitted on pooled recordings from ferret and zebra finch.

At inference, all models must be causal and take batched stimulus tensors as input, returning the predicted responses of all *N* neurons simultaneously, with shape (*B, N, R* = 1, *T*) and typically at the same temporal resolution as the input.

The repetition dimension is fixed to one because the models predict trial-averaged responses (i.e., peri-stimulus time histograms, or PSTHs). Retaining this singleton dimension also leaves room for future extensions to probabilistic modeling of neural responses, as is increasingly common in vision (see, for instance, (47)).

Between the input and output, all models follow a common four-stage template, with each stage assigned to a dedicated slot in `NeuralModel`: **(1)** an optional front-end that derives a spectrogram-like representation from the waveform, **(2)** an optional neural adaptation module (8, 48, 49), **(3)** a core network that transforms the stimulus into features shared across neurons and **(4)** a neuron-specific readout that maps these features to the predicted response of each neuron. The front ends comprise fixed mel and gammatone filterbanks as well as filterbanks that can be learned with the rest of the model, such as SincNet (45). In this modular architecture, each stage can be replaced independently. For example, a new core can be evaluated against existing ones while keeping the front-end and readout unchanged.

To implement a new model, users simply need to populate the corresponding slots in the constructor of a new model class. A `validate()` method checks that the implementation conforms to the expected architecture, while a test suite verifies additional requirements, such as causality. Once these checks have been passed, the new model can be contributed to the library through a pull request.

Finally, the library provides a range of utilities for training, evaluating, and analyzing models. For users less familiar with the standard PyTorch workflow, it includes ready-to-use trainers. However, given the many possible ways of fitting models, our philosophy is to give more experienced users full control over their training loops. Functions in the `deepSTRF.metrics` module return one score per neuron and can be reduced to scalars in various ways (e.g., ‘sum’, ‘mean’), borrowing again from the standard PyTorch syntax. In more detail, they comprise training losses (MSE, Poisson), the (noise-corrected) correlation coefficient (12, 13), the fraction of explained variance, or the signal and noise power of the responses (11). They are specifically tailored for the response tensor shapes explained above and generalize to stimuli that differ in duration and number of repeats (*Performance metrics*). To facilitate the interpretation of each model’s computational units, all models inherit a method for deriving gradient-based STRFs (also known as “gradmaps”), which quantify the gradient of each neuron’s predicted response with respect to a constant input spectrogram. For linear models, this reduces to the conventional STRF (9).

**Code snippet 1.**
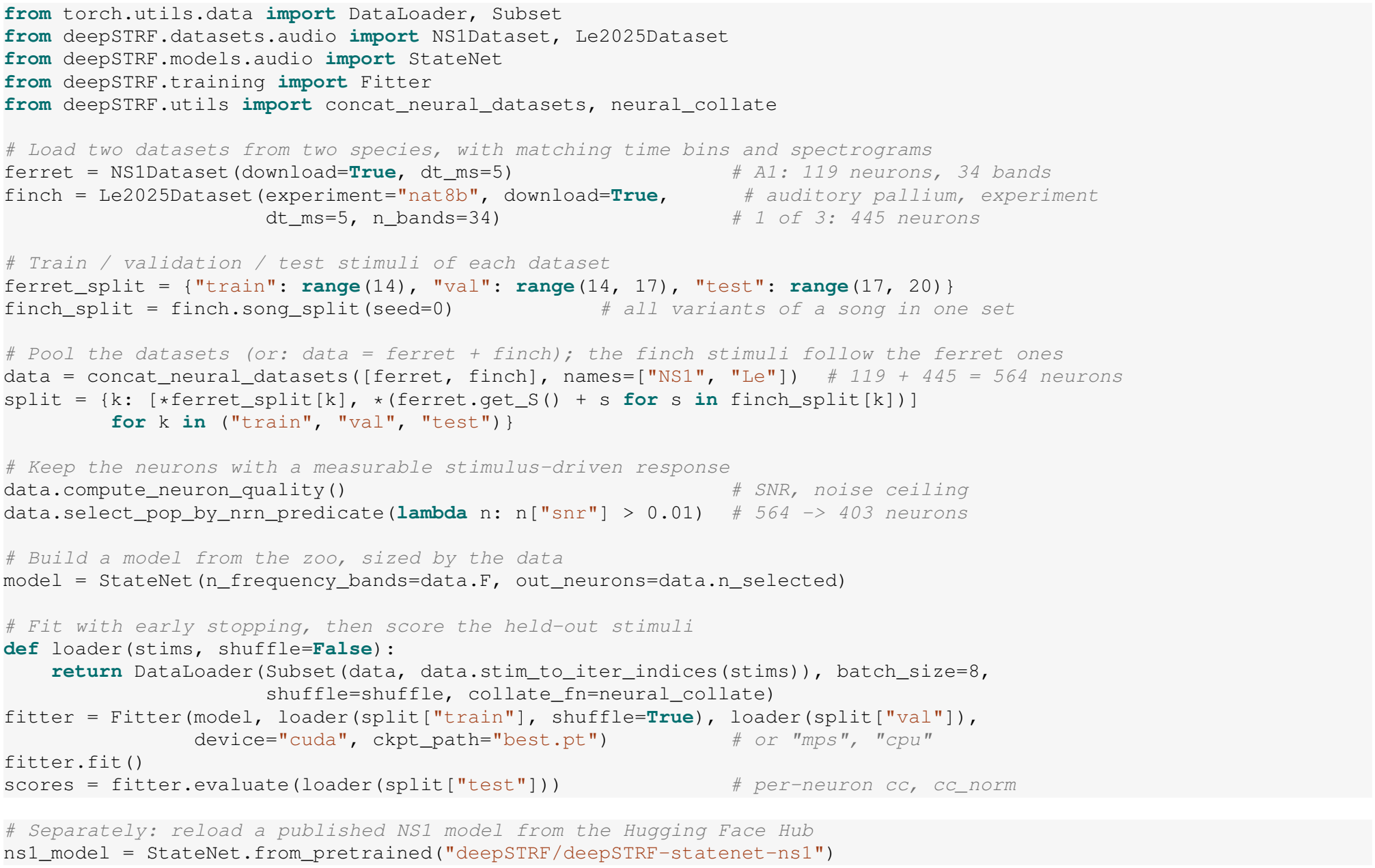
Demonstration of the deepSTRF API with a cross-species population model. Recordings from ferret primary auditory cortex (NS1, spectrogram of 34 frequency bands) and zebra finch auditory pallium (Le, experiment `nat8b`, recomputed with `n_bands=34` so that the two stimulus representations match) are split into training, validation and test stimuli, and pooled (concatenated) into one dataset (Fig. 2B). Pooling places the stimuli and neurons of the second dataset after those of the first, and tags each with its source (`names`). Of the 564 pooled neurons, 403 are selected with a filter on signal quality (SNR *>* 0.01) and are fitted by a single StateNet model that predicts all of them at once. Evaluation returns the raw and noise-corrected correlations of every neuron on the test stimuli. Other datasets and models are used by changing the class names and their arguments.

## Experiments and results

### Benchmark results

To demonstrate the broad applicability of our unified tool, we trained seven encoding models on the twelve encoding datasets of Table 2, using a single evaluation protocol without any dataset-specific tuning. The fifteen benchmark sets were drawn from eleven of these datasets (16 scored sets, AA1 being scored separately from AA2, of which it is a subset) and covered five species, auditory areas ranging from the cochlear nucleus to the auditory parabelt, both anesthetized and awake preparations, and three recording techniques (extracellular single- and multi-unit recordings, patch-clamp and two-photon calcium imaging). Altogether, they comprised approximately 44,000 neurons and 5,400 neuron-hours of responses to 7,600 distinct stimuli (Supplementary Table S1). Fig. 3 reports the predictive performances of these models per dataset.

**Fig. 3.**
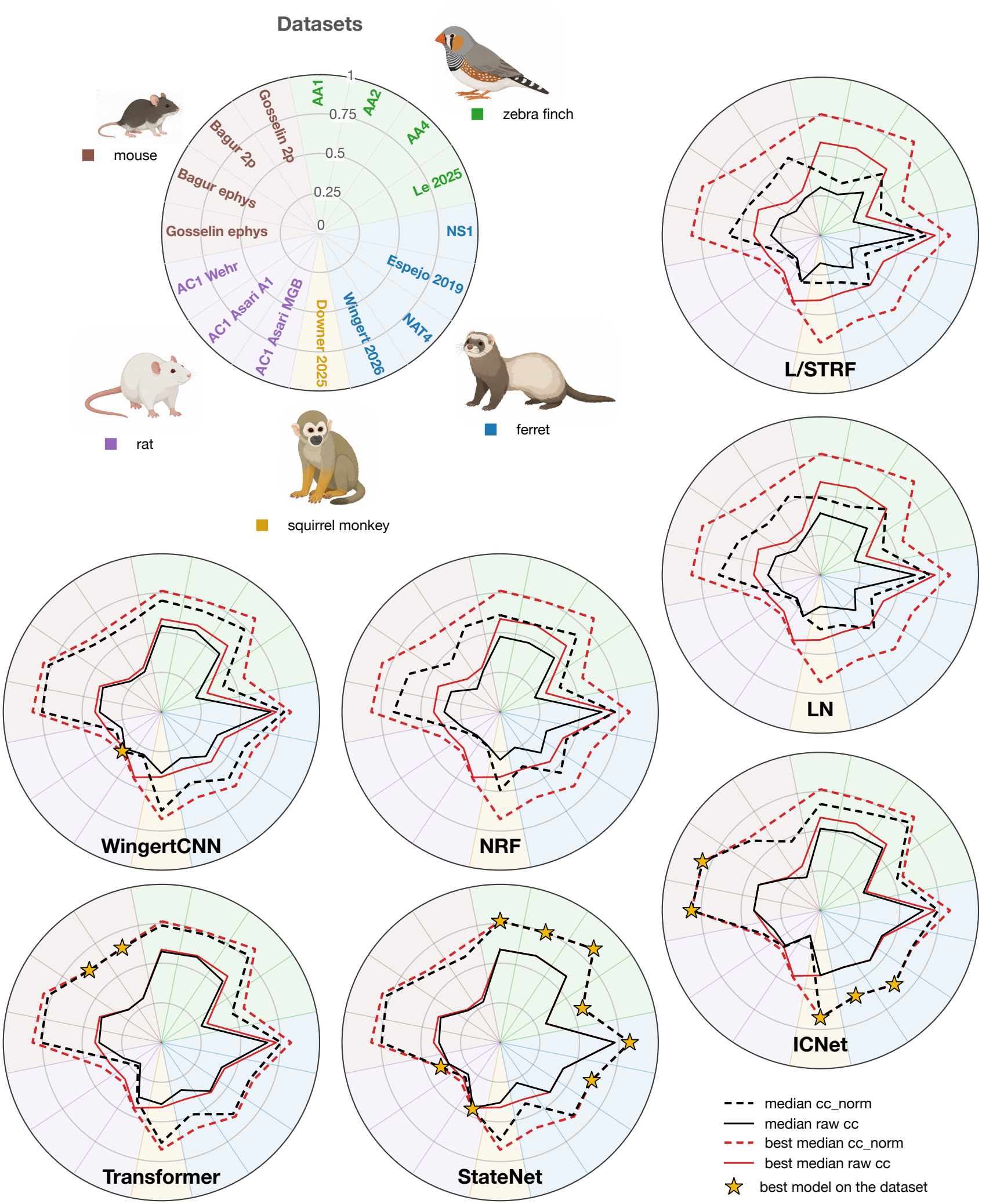
Auditory neural encoding benchmark results. Seven model architectures are trained on 15 benchmark sets following our benchmark methodology using a single pipeline. Each disk represents the performances (*cc*_norm_ and *cc*_raw_, median over neurons and mean over five seeds) of a model on each dataset (spokes). AA1 is reported on its own despite being a subset of AA2 trained jointly with the latter. AA4, Gosselin and Bagur: neurons with SNR *>* 0.01.

We first asked how much deep networks gain over classical receptive-field models across this diversity of data. On all datasets, the best deep network outperforms the three shallow models (L, LN and NRF), by a median of 0.23 in *cc*_norm_ over the linear STRF. Even with trial-to-trial variability discounted, the performance achieved by the best model depends strongly on the dataset, from above 0.8 in *cc*_norm_ on NS1 and AA4 to 0.35 to 0.45 on the three AC1 datasets. Within a dataset, the ordering of areas is shared by all models: in NAT4, for instance, every model predicts PEG less well than A1.

Because each architecture retains the same design and training recipe across datasets, with only its width adjusted to the amount of available data, the benchmark also aimed to identify a possible hierarchy among architectures. However, no single deep architecture consistently outperforms the others across all datasets, although some clear patterns emerge. For instance, StateNet achieves the best performance on eight of the 16 scored sets, including all datasets from zebra finches. By contrast, ICNet achieves the best performance on five datasets, mostly the large-scale electrophysiological recordings from ferret, monkey and mouse. The Transformer performs best on both calcium-imaging datasets, whereas WingertCNN comes out on top on only one dataset (AC1 Asari A1).

These rankings are robust: on twelve of the sixteen scored sets, the winning model not only significantly outperforms all other models across neurons but also exceeds the runner-up by more than twice the standard deviation across the five random seeds. Importantly, our benchmark also shows that these successful architectures can fall short on certain datasets despite their successes on others. For example, StateNet struggles to scale on Wingert (the largest dataset in neuron-hours) where it ranks only fourth. Similarly, ICNet ranks last on the smallest (AC1 MGB, 13 neurons), likely due to its large size requiring more training data, an observation further supported in the next section.

To ensure that our generic evaluation pipeline does not disadvantage previously published models, we compared our results with the performance scores reported in the two original studies from which we drew both models and datasets. Our benchmark includes the six datasets used by Rançon et al. (9) to evaluate StateNet, the Transformer and the three shallow models, and reproduces their main finding: StateNet again achieves the best performance among these five models on all six datasets. Using the metric adopted in that study (the mean across neurons of *cc*_norm_), StateNet even achieves higher scores than those originally reported (e.g., 0.807 versus 0.751 on NS1), although the two protocols differ in several respects (e.g., the two areas of NAT4 are fitted here with a single model). On Wingert, scored as in Wingert et al. (24) (raw correlation with the trial-averaged responses, same test sequences, 10-ms bins and neurons), our re-implementations of their CNN and linear-nonlinear models match the published medians (0.38 against 0.39, and 0.26 against 0.27). ICNet reaches 0.45, with a single fit for the whole dataset, whereas their CNN is fitted 40 times to each of their 65 recording sites.

Finally, deep encoding models of two-photon recordings are well established in vision (17, 50, 51), but to our knowledge they had not been applied to auditory calcium imaging, which has only been modeled with linear or second-order receptive fields, or with a hand-designed multilayer model of cluster-averaged responses (52). In the two studies that released the calcium-imaging datasets integrated into `deepSTRF`, deep networks served as task-trained references for representational similarity analyzes but not as predictive models of the recorded neurons (53, 54). Our models achieve accurate predictions, with best scores of 0.64 against 0.53 for the linear STRF on Gosselin (auditory cortex), and 0.64 against 0.45 on Bagur (auditory cortex, thalamic boutons and inferior colliculus). Therefore, `deepSTRF` deep encoding models explain substantially more of the stimulus-driven variance of auditory calcium signals than linear STRFs.

Taken together, these results show that a single pipeline applies across a wide range of species, auditory areas and recording techniques, matches or exceeds the accuracy reported in two previous studies, and extends deep encoding models to auditory calcium-imaging data. Although the best-performing deep network outperforms the shallow models on every dataset, no single architecture, among those tested, consistently achieves the best performance across all datasets. This highlights the need to compare architectures on a dataset-by-dataset basis using a common benchmarking framework.

### Scaling with model size, data and dataset concatenation

Any single dataset provides only a limited sample of the auditory system. Across the 15 sets of our benchmark, the median set comprises 561 neurons, each recorded in response to an average of only 4 minutes of sound (Supplementary Table S1). Next, we investigated the extent to which prediction accuracy is constrained by model capacity and data availability, a question recently addressed at scale for the mouse visual cortex (55), first within individual datasets and then across pooled datasets. We focused these experiments on ferrets and zebra finches (ZFs), the two most extensively represented species in our curated datasets. To assess whether and to what extent benchmark performance could be improved, we selected the best-performing model for each species: ICNet for ferrets and StateNet for ZFs.

We first investigated whether increasing network width improves predictive performance when the amount of training data is held constant. To this end, we refitted each dataset-specific model at the four model-size tiers used in the benchmark (S to XL, more details in Supplementary Table S2), which differ only in network width while sharing the same training recipe (Fig. 4A). In ferrets, wider networks predict the three largest datasets better, by about 0.02 in *cc*_norm_ from S to XL, but on NAT4 and Wingert the gain saturates between L and XL, even though Wingert holds over ten times more data than the others. By contrast, on NS1, which contains only 3.3 neuron-hours of recordings, prediction accuracy deteriorates sharply as network width increases, and one in six training runs fails to converge at each of the M, L and XL tiers.

**Fig. 4.**
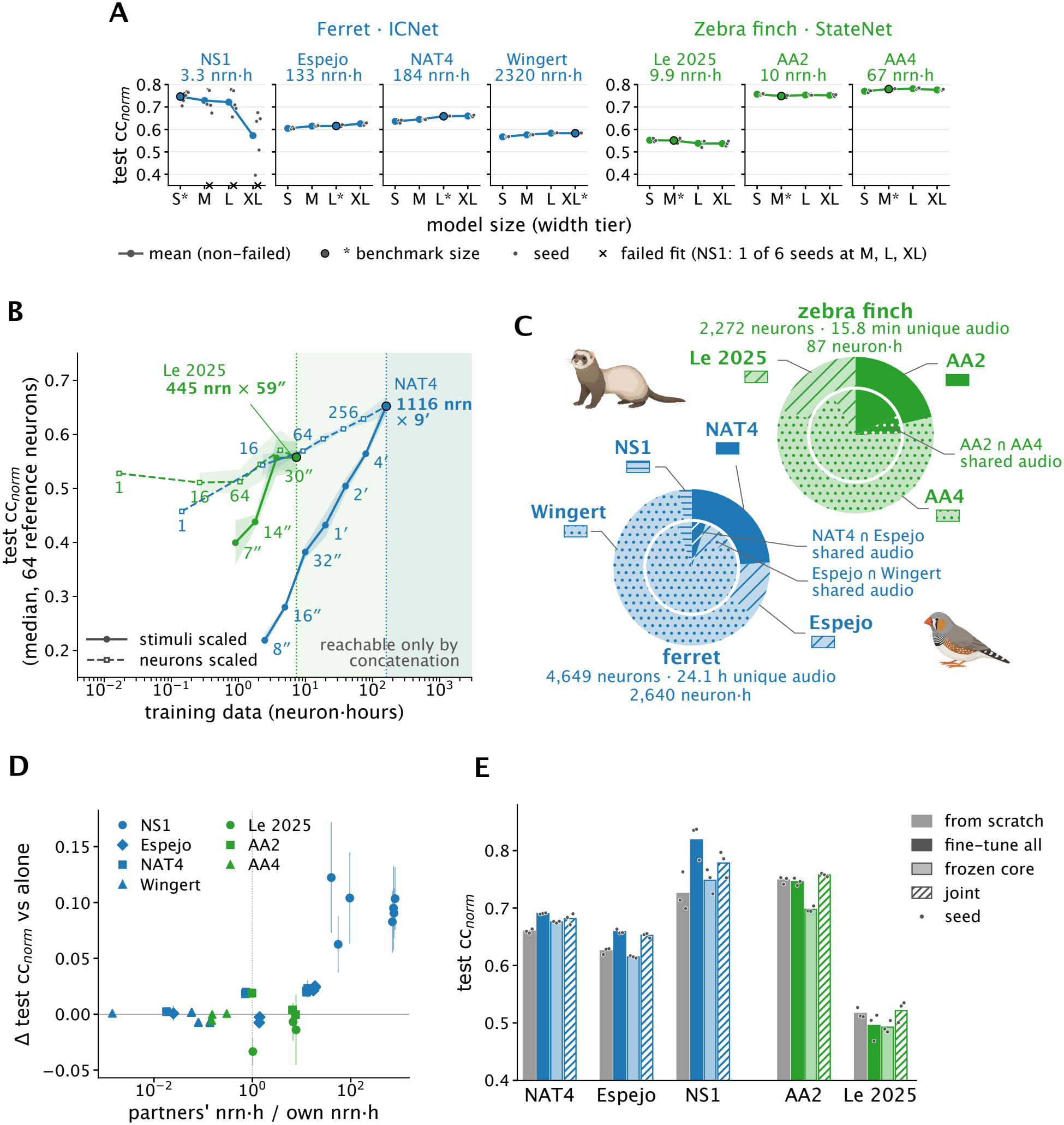
Scaling of performances with model size and data quantity. Test *cc*_norm_ scores are the median over neurons and mean over three seeds (six for NS1 in ***A***). ***A***. Scaling with model size at full data. Bold font indicates the size used in the benchmark. ***B***. Data scaling. Solid, training stimuli subsampled with the full population (labels: duration of training sound); dashed, neurons subsampled with the full stimulus set (labels: number of neurons); y, median over 64 fixed reference neurons per dataset; band, ±1 s.d. over seeds; black-edged dot, full dataset; shading, amounts of data larger than the dataset, reachable only by combining datasets. ***C***. Composition of the concatenated datasets. Outer ring, neurons; inner disk, unique sound (silences excluded, shared sounds drawn with both textures); slices below 5% of a disk are widened to 5% for readability. The two species are not drawn to a common scale. ***D***. Gain of joint training on concatenated datasets. One point per dataset and combination of datasets containing it. x, neuron-hours of the other datasets divided by those of the dataset itself; y, change in test *cc*_norm_ relative to the dataset trained alone, paired by seed; bars, ±1 s.d. over seeds. ***E***. Comparison of performances achieved by different training strategies. All conditions use the model sizes corresponding to the largest dataset of the species (ferrets: Wingert, XL; zebra finches: AA4, M).

Wider networks therefore appear more difficult to train with such limited data. Indeed, we consistently observed that NS1 fits initially predict an almost constant response, with larger models taking longer to escape this plateau during training. In some cases, early stopping even terminates training before any substantial improvement occurs. The relatively small ZF datasets, with 10 to 67 neuron-hours, may explain why they behave like a milder version of NS1: across sizes, StateNet’s accuracy changes by at most 0.015 on each of them. Thus, increasing model size can improve prediction accuracy, but only when sufficient training data are available. We therefore turned next to the effect of training data quantity.

We then asked how accuracy grows with the amount of training data, and whether it matters if the data come from more sounds or from more neurons. To this end, we varied the amount of training data within individual datasets by either subsampling the training sounds or subsampling the neurons (Fig. 4B). Both quantities were expressed in neuron-hours (nrn · h), defined as the sum, across neurons, of the duration of sound presented to each neuron, excluding silence. To compare all points, each model was scored on the same 64 reference neurons, chosen to match the whole dataset in area, animal, firing rate, reliability and best frequency. On NAT4, ICNet accuracy increases linearly with the logarithm of the total duration of training sounds, from 0.22 to 0.65, with no apparent sign of saturation. Increasing the number of neurons while keeping the full set of training sounds also improves accuracy linearly with the logarithm of neuron-hours, from 0.46 for a reference neuron fitted individually to 0.65 when fitting all 1,116 neurons jointly. However, the rate of improvement is only about one-quarter of that achieved by adding training sounds. Adding neurons provides additional responses to sounds the model has already encountered, whereas adding sounds exposes the model to new auditory conditions. The latter likely imposes stronger constraints on the model, encouraging it to learn more general and useful features.

For zebra finches, we used Le 2025, the only dataset for this species in which all neurons were presented with the same set of stimuli, ensuring that increasing the number of neurons does not also increase the diversity of training sounds. StateNet rises from 0.40 with 9 training stimuli (7 s) to 0.56 with 38 (30 s), but no further with all 76. This could be explained by the small amount of new input statistics brought here by more stimuli, as the 76 training sounds are masked or occluded variants of six songs, so that a random half of them already contains nearly every song. Increasing the number of neurons also brings little benefit to StateNet: prediction accuracy for a reference neuron is essentially unchanged whether it is fitted individually or as part of a model trained on all 445 neurons. Models trained on intermediate populations of 16 to 64 neurons even perform slightly worse (by 0.05). Nevertheless, fitting a single model to the entire population is considerably more stable and computationally efficient than fitting a separate model for each neuron.

Within a dataset, increasing the amount of training data improves prediction accuracy, particularly when it introduces new sounds. Moreover, as accuracy has not yet reached a plateau even with the full NAT4 dataset, further improvements will require additional data from other recordings. This limitation is one of the main motivations for our dataset-concatenation feature. Because `deepSTRF` provides a common interface across datasets, a single model can be trained jointly on several datasets: the core is shared across all neurons, while each neuron’s readout is trained only on the sounds presented to that neuron (see the *Joint training on multiple datasets* subsection). We therefore pooled the datasets of each species (Fig. 4C): NAT4, Espejo, NS1 and Wingert for the ferret, and AA2, AA4 and Le 2025 for the zebra finch. We trained one model on every combination of two or more datasets of a species, 11 for the ferret and 4 for the zebra finch, at the benchmark size of the largest dataset (XL for ferrets, M for zebra finches). The performance on each dataset was then compared with that of the same model trained on that dataset alone, with the same inputs, split and over 3 seeds (Fig. 4D). In ferrets, smaller datasets benefit from being trained with larger ones, whereas the largest, Wingert, is unaffected (within 0.01 in every combination). As observed within individual datasets (Fig. 4B), adding new sounds brings the greatest gains: each dataset benefits only from datasets containing a larger amount of sound than itself (NS1: 1.7 minutes; NAT4: 10 minutes; Espejo: 44 minutes; Wingert: 23 hours).

This pattern is particularly clear for NAT4 and Espejo. The sounds in NAT4 correspond to the first second of the 4-s stimuli used in Espejo. Consequently, Espejo contains more distinct sound material but fewer neuron-hours (133 versus 184). NS1, the smallest dataset, gains the most: pooled with larger datasets, the XL ICNet that predicts NS1 poorly or fails to train on it alone (Fig. 4A) trains successfully in every joint fit. In zebra finches, by contrast, joint training brings little: accuracy changes by less than 0.02 in all combinations but one, in which Le 2025 loses 0.033 when trained with AA2. Two factors may contribute. First, the finch partners add at most about 15 minutes of sound to a dataset, whereas Wingert adds 23 hours to each of the other ferret datasets. Because the joint model takes the size tier of its largest dataset, the joint finch model also keeps the M size of the single-dataset models, whereas the joint ferret model is one tier larger than most of its single-dataset counterparts (XL against L). A core whose capacity does not grow while it serves several datasets may receive conflicting training signals, which is consistent with the loss on Le 2025. Second, the StateNet architecture used for zebra finches may itself draw less from added datasets than ICNet: in pilot experiments on NAT4 and Espejo pooled, it gains 0.004 on NAT4, against 0.015 for ICNet.

Joint training is not the only way to leverage a larger dataset: a model core can also be pretrained on it and then fine-tuned on a smaller one (Fig. 4E). We compared four approaches, each using a large model fitted to a given smaller dataset: training from scratch; fine-tuning from the core of a model pretrained on the largest dataset available for that species (Wingert for ferrets and AA4 for zebra finches); fine-tuning with the core frozen; and joint training on all datasets available for that species. In ferrets, the fine-tuned Wingert core outperforms both the model trained from scratch and the joint model. Its core has learned from the 23 hours of sound of Wingert, and fine-tuning then adapts all of it to the smaller dataset, whereas the joint model shares a single core among all the datasets. Keeping the core frozen and training only the readouts helps on NAT4 and NS1 but not on Espejo. In zebra finches, the AA4 core does not transfer: fine-tuning it matches or underperforms training from scratch, and freezing it does worse. Wingert, with 25 times more sound than the other ferret datasets combined, clearly meets this condition, whereas AA4 holds only about twice as much as its partners. In summary, increasing model size improves prediction accuracy only when sufficient data are available for training. Additional data bring the greatest gains when they introduce new sounds, a resource that individual datasets quickly exhaust. Pooling datasets or pretraining a model core on the largest dataset and fine-tuning it on smaller ones both prove to be viable strategies for improving predictions on smaller datasets by leveraging the sounds and neurons available in larger ones. Importantly, joint training does not come at the expense of the largest dataset, provided that it contains substantially more sound material than the others combined. This condition is met for ferrets, but not yet for zebra finches.

### A functional atlas of ferret neurons from a shared readout space

Pooling datasets may not only improve predictive accuracy, as shown in the previous section, but also embed neurons from different datasets in a shared feature space. In a joint model, all neurons are predicted from the same set of features, extracted by the shared core, but through neuron-specific readout vectors, each comprising 256 weights over these features. Consequently, neurons with similar readout vectors are expected to respond to sounds in similar ways, regardless of the dataset from which they originate.

The readout vector can therefore serve as a functional signature of each neuron, enabling comparisons across recording sites, animals and datasets, as recently demonstrated in studies of the visual system (51, 56–58). Readouts of separately trained models cannot be compared in this way, since each readout is defined relative to its own core. We analyzed the readouts from a joint ICNet model trained on the four ferret datasets (4,649 neurons; (10, 35, 37, 38)). Three datasets (Wingert, NAT4 and Espejo) comprise recordings from awake ferrets collected in the same laboratory, whereas NS1 comprises recordings from anesthetized ferrets collected in a different laboratory. We investigated whether the readout vectors capture not only neuronal response properties but also anatomical and physiological characteristics reported in the original studies, none of which were provided to the model during training. We compared readout vectors using cosine similarity, which measures how similarly two neurons combine the core features, irrespective of their response gain. We excluded the bias term, which determines each neuron’s mean response level (see Supplementary Note 4).

To visualize this 256-dimensional space and gain insight into how ferret neurons are organized within it, we used UMAP (59) to embed the readout vectors in two dimensions. UMAP constructs the embedding based on the 15 nearest neighbors of each neuron. It preserves local neighborhood structure but not distances between more distant groups (Fig. 5A).

**Fig. 5.**
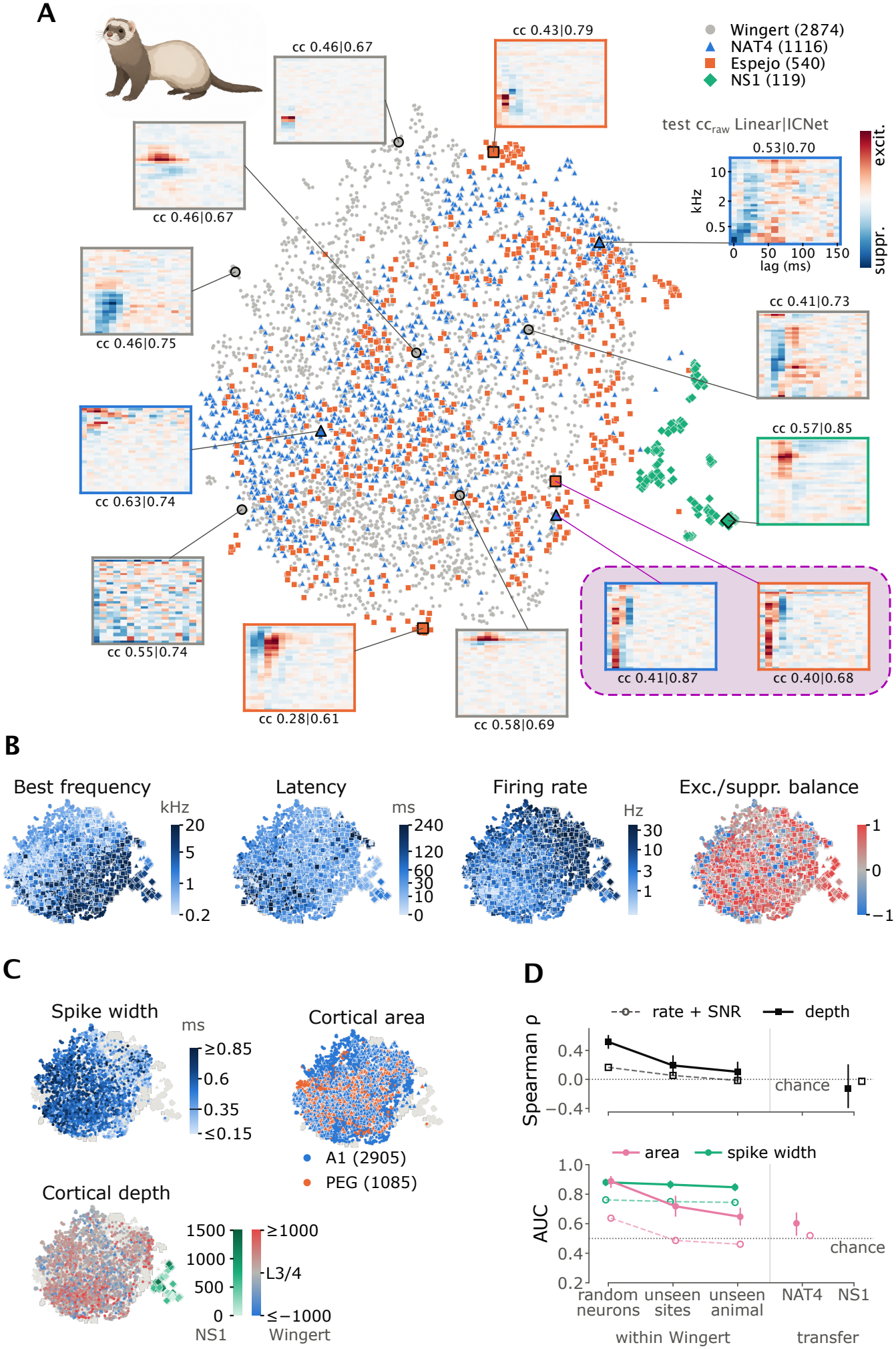
Readout vectors in a joint ferret model. *Best viewed on a monitor*. ***A***. UMAP embedding of the 4,649 readout vectors of the ICNet model trained jointly on the four ferret datasets. Icons: STRFs of 12 example neurons uniformly spread over the map, estimated from the recorded responses. Raw CCs correspond to the test score achieved for each unit. ***B***. Same map colored by properties measured from the recorded responses: best frequency (BF), latency, mean firing rate, and excitation/suppression balance of the STRF. gray: neurons whose STRF has no bin beyond three standard deviations (2.8 %, see Methods). ***C***. Same maps colored by labels never used in training: spike width, cortical depth (NS1 and Wingert depths differ in scale and reference), cortical area; gray: no label. ***D***. Decoding of the labels from the readout vectors. Top: depth (Spearman *ρ*); bottom: binary labels (AUC). Filled markers: decoding from readout vectors; open markers: from firing rate and SNR. Error bars: 95 % bootstrap confidence intervals over recording sites.

The resulting map reveals a continuous cloud encompassing the three datasets from the same laboratory, alongside a distinct, separate group corresponding to NS1. Counting neighbors in the full readout space quantifies this picture: a NAT4 or an Espejo neuron has two to four times more neighbors from its own dataset than expected from that dataset’s share of all neurons, most of the others being Wingert neurons, whereas the neighbors of an NS1 neuron are almost all (98 %) from NS1. If the readout space reflects how neurons respond to sound, neurons with similar readouts should also have similar spectro-temporal receptive fields (STRFs), which is the case in practice, as shown in the Fig.5A example (purple pair). Namely, the STRF of a neuron correlates with those of its 15 nearest neighbors from other recording sites (median over neurons of the mean Pearson *r*, 0.14, against 0.005 for random neurons of the same datasets), and still with those of its nearest neighbors from other datasets (*r* = 0.08, against 0.003). These correlations are limited by the noise of the STRFs, which predict the test responses of NAT4, Espejo and Wingert only moderately, like the linear STRF of the benchmark (Fig. 3); in NS1, where the STRFs predict the responses better, the STRFs of neighbors correlate at 0.53.

We then examined which response properties organize the readout space, and colored the map in Fig. 5B according to functional properties derived from the recorded responses: the best frequency (BF) and latency of the spectro-temporal receptive field (STRF), firing rate, and the balance between the excitatory and suppressive lobes of the STRF, ranging from +1 (purely excitatory) to −1 (purely suppressive). Within Wingert, the properties vary smoothly on the map: the property of a neuron correlates with the mean of its nearest neighbors on the map. Firing rate is the most smoothly organized (*ρ* = 0.80) and shows a clear gradient across the map. BF is almost as smooth (0.74), although it is unrelated to firing rate across neurons (Spearman correlation −0.03), followed by latency (0.57) and the excitation/suppression balance (0.33).

The response timescale and the responses to sound onsets and offsets are less smoothly organized (0.32 to 0.47; Supplementary Fig. S1). The readout space is therefore organized mostly by the firing rate and the frequency tuning of the neurons, two independent properties, and to a lesser extent by their temporal properties. The separate NS1 group also differs on these properties: compared with the three datasets of awake animals, its neurons fire more, are tuned to higher frequencies (median BF 7.9 kHz, against 1.0 to 3.0 kHz), respond on a shorter timescale, and none has a negative excitation/suppression balance. A previous study also reported faster response dynamics in NS1 than in NAT4: using a model with adaptive onset and offset channels, it found shorter fitted time constants for NS1 neurons than for NAT4 neurons (8). The readout vectors thus consistently set the NS1 neurons apart from the more than 4,500 neurons recorded in awake animals, although the available data do not tell whether this reflects anesthesia, the experimental preparation, spike sorting or the stimuli.

The properties above are all measured from the responses the model is trained to predict, so their presence in the readouts was half-expected. A stronger test is whether the readouts also carry properties of the neurons that the model never had access to, such as their anatomical position or cell type; if they do, the shared space could be used to infer these properties in datasets where they were not recorded. We therefore examined three such labels: cortical area (A1 or PEG), cortical depth, and spike width, a proxy for the distinction between inhibitory interneurons (narrow spikes) and excitatory neurons. Area is labeled in Wingert and NAT4, depth in Wingert and NS1 (with different references), and spike width only in Wingert. On the map (Fig. 5C), the narrow-spiking neurons concentrate in one region at the upper right quarter of the map. The other labels are more mixed: the nearest neighbors of a Wingert neuron share its area in 70 % of cases, against 62 % at random.

We then decoded each label from the full readout vectors with a *k*-nearest-neighbor (*k*NN) decoder, under three cross-validation schemes of increasing stringency: neurons split at random, unseen recording sites, and an unseen animal; as a control, the same labels were decoded from the firing rate and SNR of each neuron (Fig. 5D; Methods). Cortical area and depth are decoded well when neurons are split at random, but much less in unseen sites and in an unseen animal, where area remains weakly but significantly above chance (AUC 0.65), unlike with the control, and depth is no longer decoded. Spike width, in contrast, is decoded equally well in all three schemes (AUC 0.85 to 0.88) and better than by the control (0.74 to 0.76): the readout vectors carry information about spike width beyond firing rate and SNR, even in an animal that the decoder has never seen.

Decoders trained on all Wingert neurons can also be applied to the other datasets, allowing these neural properties to be inferred even *retrospectively*, when the corresponding labels are unavailable. When labels are available in another dataset, this transfer can be evaluated, providing an opportunity to assess whether the results generalize across animals. In NAT4, area can be decoded above chance (AUC = 0.60), although only marginally better than by the control (AUC = 0.52). Spike width, which generalizes best across animals, was never measured outside Wingert, so that the decoder provides an estimate that cannot be checked directly. In NAT4, it gives a mean probability of being narrow-spiking of 0.20, close to the 17 % of narrow-spiking neurons in Wingert and consistent with inhibitory interneurons forming a minority of cortical neurons (60). A logistic-regression decoder largely agrees with *k*NN on NAT4, but not on Espejo and NS1, where the estimate is therefore less robust.

In summary, `deepSTRF` allows the readouts of a single model trained on multiple datasets to define a shared functional space. This space captures general information about neuronal properties, including properties that were not provided during training, and can be used to infer them in datasets where they were not measured.

### Comparing two species *in silico* with sounds never presented to the animals

Beyond comparisons within a single species, trained encoding models make it possible to compare species entirely *in silico*. Because the models can be presented with any sound, species recorded in different laboratories, using different methods and stimuli, can be compared using identical acoustic inputs.

As a proof of concept and a further demonstration of its capabilities, we used `deepSTRF` to investigate whether successive stations along the ascending auditory pathways of mice and zebra finches encode the temporal structure of sounds in similar ways. We followed Bagur et al. (54), who compared two codes of the same population: a *“time-averaged”* code (i.e., the vector of the neurons’ mean responses) and a *“time-resolved”* code (i.e., the concatenation of their responses over time bins). Each code provides a matrix of similarities (Pearson *r*) between the responses to a set of probe sounds, as in representational similarity analysis (RSA; (28)). We then defined a *“gap”* as the mean similarity in the time-averaged matrix minus that in the time-resolved matrix; this procedure is illustrated in Fig. 6A and detailed in the corresponding Methods. A positive gap means that sounds evoking similar mean responses are told apart by the timing of the responses. We computed the gap on the predictions of the benchmark StateNet models of eight mouse populations, recorded with electrophysiology and/or two-photon imaging in the cochlear nucleus (CN), inferior colliculus (IC), thalamus (TH) and auditory cortex (AC) by Gosselin et al. (53), Bagur et al. (54). In the zebra finch, we analyzed four auditory stations, all recorded using electrophysiology (40): the midbrain nucleus MLd, the thalamic nucleus ovoidalis (OV), Field L, and the caudal mesopallium (CM).

**Fig. 6.**
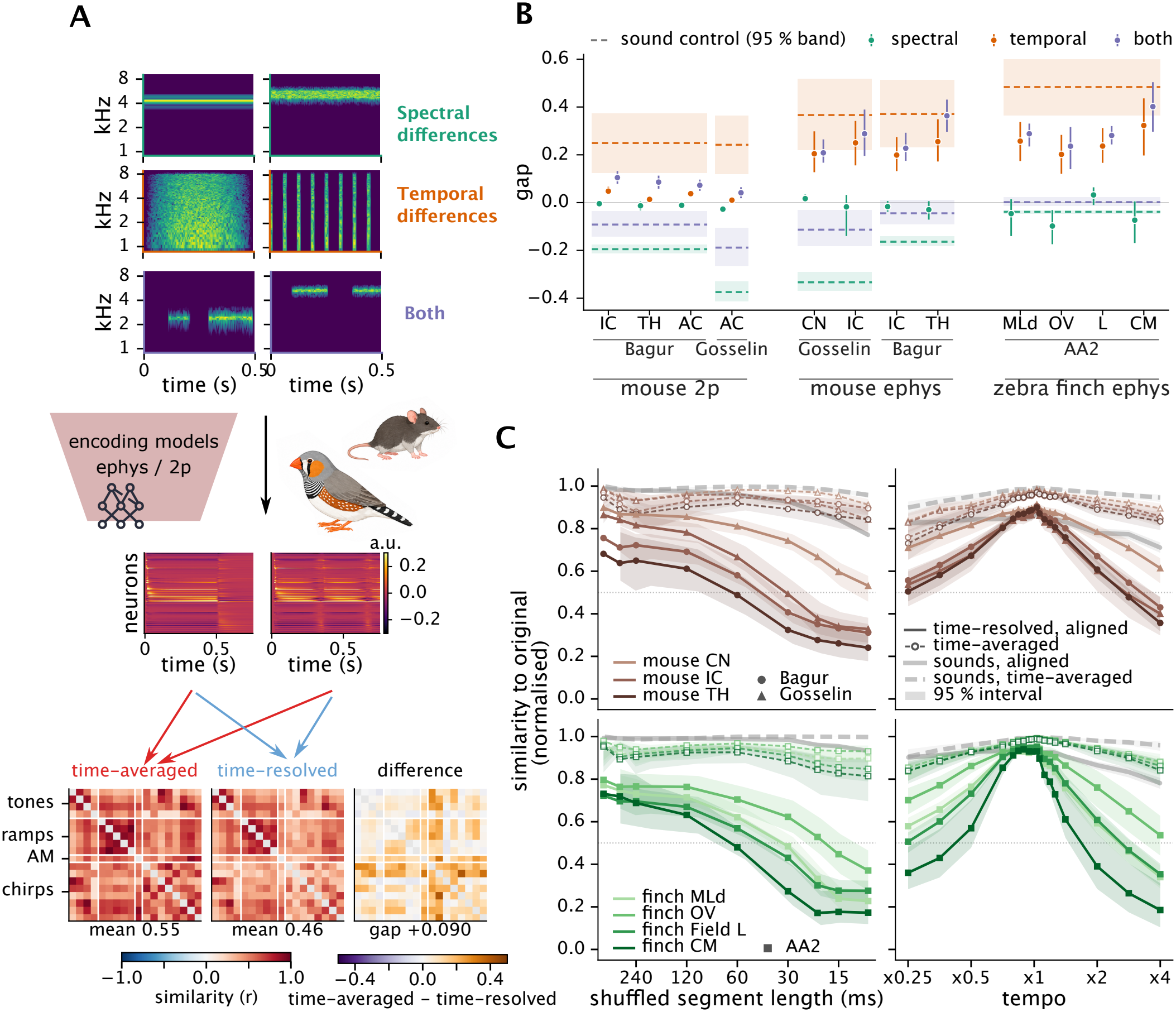
Time-averaged and time-resolved codes in mouse and zebra finch models. ***A***. Approach. Top: two examples from each of three families of synthetic sounds, differing only in spectrum, only in time course, or in both (finch versions). Middle: the encoding models predict population responses. Bottom: sound-by-sound similarity (Pearson *r*) of the time-averaged and time-resolved codes of the same model on held-out sounds from Bagur et al. (54), and their difference. The gap is the mean of the difference over sound pairs. ***B***. Gap per population and sound family (StateNet, mean prediction over five seeds; 95 % intervals from a two-factor bootstrap over sounds and neurons, 1000 resamples). Dashed lines and bands: the same measure on the sounds themselves (each model’s input, one frequency band per unit), at the time resolution of the group (5 ms for electrophysiology; the imaging frames of each two-photon dataset) with a 95 % interval over sounds. ***C***. Similarity of the responses to transformed natural sounds with the responses to the originals, normalized so that 1 is the original and 0 is a different sound, against the shuffled segment length (left) and the tempo factor (right), for the 100 natural sounds shared by both species. Electrophysiology populations only (two-photon frames are too coarse for segments of tens of milliseconds, see Methods).

Before using the models for these comparisons, we checked that they reproduce the gaps measured in the recordings. On sounds held out from training, the predicted gaps follow the recorded ones across the eight mouse populations (Spearman *ρ* = 0.93), shifted down by a roughly constant amount (median 0.05; Supplementary Fig. S2), and in ZFs, recorded and predicted gaps on songs are both large. The models thus preserve how the gap differs between sounds and populations, although they slightly underestimate its value, and we therefore used them for such comparisons.

To find which acoustic differences in the timing of the responses, we built three families of 32 sounds, differing only in spectrum (tones and noise bands), only in time course (modulations, gaps, bursts and ramps of broadband noise), or in both (sequences of pips, bursts and sweeps). As expected from this design, the models predict small gaps for spectral differences (−0.10 to +0.03), since flat envelopes leave little timing to tell apart, and large gaps for time-course differences in every ephys population of both species (+0.20 to +0.32; Fig. 6B). Sounds differing in both give similar gaps.

A gap in a population could simply be inherited from the sounds, so each population must be compared with the gap that the sounds already carry before any neural processing, as Bagur et al. (54) did with a model of the auditory nerve. We computed this reference on the input spectrogram of each model, taking each frequency band as a neuron. For time-course differences, the input gap exceeds that of every ephys population by 0.11 to 0.28, more than the offset between models and recordings, meaning that these populations reduce the timing differences between sounds. The 2p populations have much smaller gaps than the ephys ones, although the released imaging data are already deconvolved, and the input spectrogram averaged over imaging frames keeps a large gap (+0.24 to +0.25). The ephys IC datasets of the two releases do not differ in any family (bootstrap test over sounds and neurons, *p* ≥ 0.24), a positive sign that the models capture properties of the area and not dataset idiosyncrasies or batch effects.

We then investigated whether the models reproduce the main finding of Bagur et al. (54), that the gap closes in the auditory cortex, which they recorded with imaging only. The models of the imaged populations reproduce this decrease, with a smaller gap in AC than in IC for sounds differing in time course or in both, although they also predict a small gap in TH, where the recorded one is as large as in IC (Supplementary Fig. S2). In the ephys populations, on the contrary, the predicted gap tends to increase along the pathway and is largest at its highest recorded station, TH in the mouse and CM in the zebra finch. This increase comes from the time-resolved responses, which become more specific to each sound, while the time-averaged similarity stays nearly constant. The zebra finch thus follows the same pattern as the mouse ephys, although its stations cannot be paired one to one with those of the mouse. Whether the gap closes in a time-averaged code therefore depends on the recording method and the sounds presented, as well as on the area.

Finally, to compare the two species more directly, we presented the same 100 natural sounds to the mouse and zebra finch models. Because the two species have different hearing ranges, we chose probes with most of their spectral power in the overlapping frequency band (between 2 and 8 kHz). We also restricted the comparison to electrophysiology, since imaging frames are too long (about 32–44 ms) for the timescales examined here. We shuffled each sound in segments of 375 down to 10 ms, or changed its tempo while keeping its pitch, and compared each response with the response to the original sound passed through the same transformation (61, 62), on a scale where 1 is the original and 0 the mean similarity to other sounds. The integration window of a population is the segment length at which this aligned similarity of the time-resolved code falls to 0.5, as shown in Fig. 6C and Supplementary Table S3. On the other hand, the time-averaged code, which ignores timing, stays close to 1 throughout. In the mouse, the window lengthens along the pathway, from below 10 ms in CN to 31 and 43 ms in the two IC datasets and 64 ms in TH. In the zebra finch, whose pathway runs from MLd to OV, Field L and CM, the thalamic OV has the shortest window (18 ms), followed by MLd (32 ms), Field L (42 ms) and CM (66 ms), all pairwise differences significant. The midbrain windows of the two species are thus similar, with MLd between the two IC datasets, but the thalamus integrates over the longest window measured in the mouse and the shortest in the finch (*p* ≤ 0.001), and the mouse thalamus does not differ from the highest finch station, CM (*p* = 0.85). Tolerance to faster tempos follows the same order (Supplementary Table S3), and CM is the only area whose responses also break for slow-downs. In these models, the two species thus share a coding scheme in which temporal information is represented by time-resolved activity patterns over integration windows that become progressively longer toward the forebrain. However, they differ in where along the auditory pathway this temporal integration increases, with the most pronounced differences occurring in the thalamus.

### Decoding vocalizations from budgerigar vocal-motor cortex

The simple structure and API of `deepSTRF` model and dataset classes, as well as training utilities, naturally make them usable both for neural encoding (sounds → neurons) and sound decoding (neurons → sounds), as demonstrated in Supplementary Code snippet S1.

We illustrate this on single units recorded in the anterior arcopallium (AAC) of four budgerigars while the birds produced warble song and calls (63). AAC is a vocal-motor area, and each bird’s vocalizations were recorded using a skull-mounted piezoelectric microphone synchronized with their own neural recordings. Each bird contributes 43 to 81 simultaneously recorded single units (220 in total) and 81 to 315 s of vocalizations, annotated by the original authors as *vocal elements*, that is, sounds separated by silence. Following their definition, a *warble bout* is a run of at least three elements separated by gaps shorter than 1 s, and every other element is a *call*. Each bout and each call forms one *segment*, which starts 300 ms before vocal onset; bouts longer than 5 s are cut into consecutive segments. The summed spike count of all units of a bird tracks the vocal envelope very closely and leads it by 20–30 ms (Fig. 7A).

**Fig. 7.**
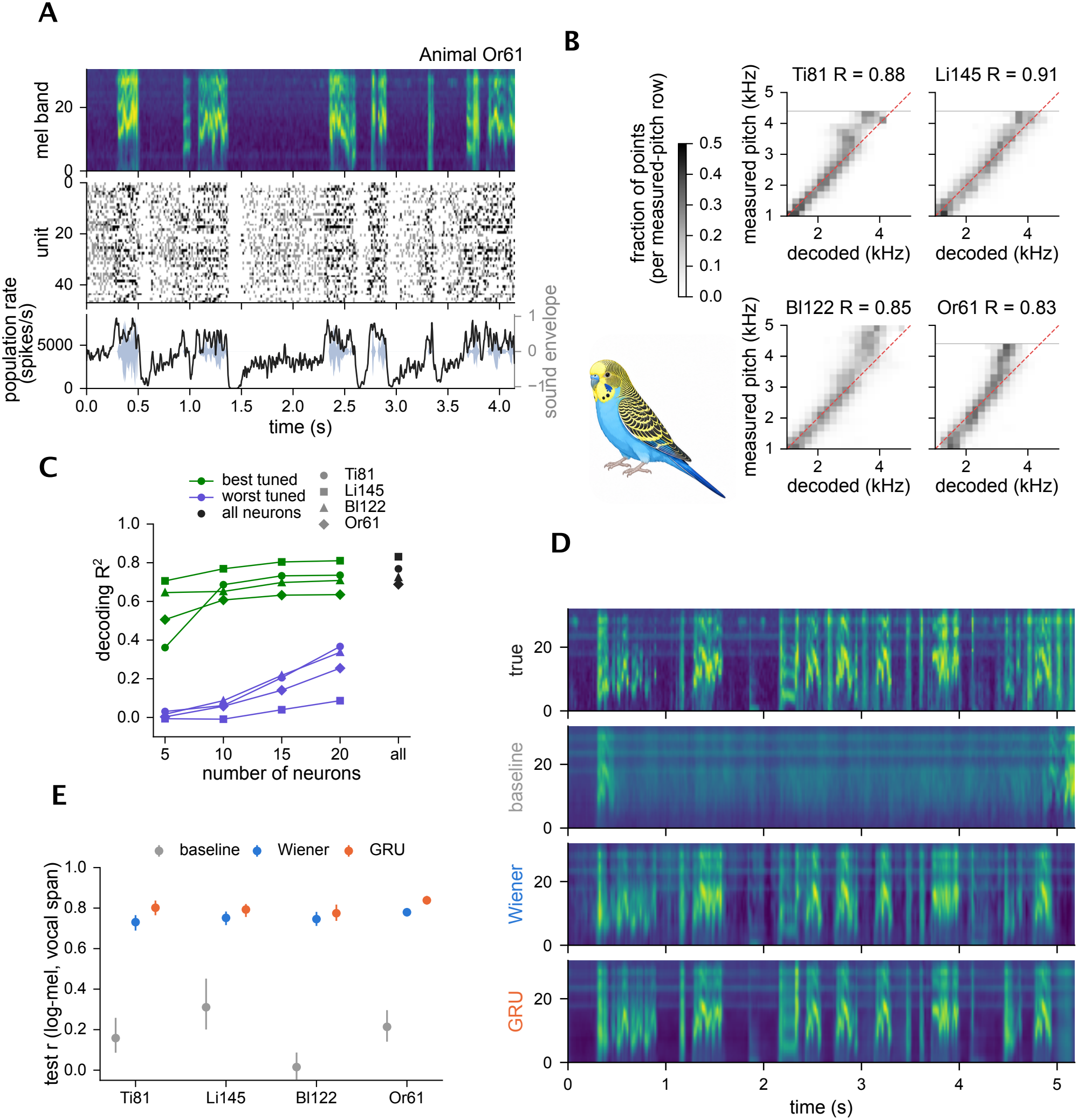
Decoding vocalizations from budgerigar vocal-motor cortex. ***A***. A held-out warble segment of one bird (Or61): log-mel spectrogram of the bird’s voice (top), raster plot of its 43 units (middle), and summed spike count against the vocal envelope (bottom, both z-scored). ***B***. Pitch decoding after Yang and Long (63): distribution of decoded pitch for each measured pitch (rows normalized; rows with fewer than 50 time points left blank), for each bird. Red dashed line: identity. ***C***. Cross-validated *R*^2^ of pitch decoding with the 5 to 20 units most (green) or least (purple) tuned to pitch, and with all units (black), for each bird (markers). ***D***. Spectrogram of a held-out test segment and its reconstructions by the naive baseline, the linear decoder and the GRU, on a common color scale. ***E***. Correlation between decoded and true log-mel spectrograms on the test segments (resp. 17, 17, 19 and 26 per bird), for each bird and decoder. Error bars: 95 % bootstrap intervals over test segments.

Yang and Long (63) decoded a single acoustic feature from these recordings, the fundamental frequency (pitch), by linear regression from the spike counts of all units in the 25 ms window ending 5 ms before each 1 ms time point, restricted to strongly harmonic sounds and evaluated by leaving out one vocal element at a time. We repeated this analysis on the `deepSTRF` dataset, estimating pitch from the microphone signal with the YIN algorithm (64) and keeping, for each bird, the most periodic half of the time points without dominant low-frequency energy, following Yang and Long (63). The Pearson correlation between decoded and measured pitch, pooled over held-out time points, is 0.87 ± 0.04 (mean ± s.d., *n* = 4 birds; Fig. 7B), close to and even slightly higher than the 0.84 ± 0.05 reported in the original study. As in that study, a few strongly pitch-tuned units carry much of this information: the five units with the largest pitch tuning index (the range of their mean firing rate across four 1 kHz pitch bands, divided by the square root of their mean firing rate) reach a cross-validated *R*^2^ of 0.36 to 0.71, whereas the five least tuned units reach at most 0.03 (Fig. 7C). Thus, we reproduce the previously published finding that produced pitch is accurately decodable from motor neural activity in vocalization-related areas.

We then turned to a substantially more difficult task: decoding the sound itself, in the form of a spectrogram. The latter is indeed a much broader target than pitch, since every frequency band of every bin must be predicted, including noisy, low-frequency and silent ones. For each bird, segments were split into training, validation and test sets holding about 70, 15 and 15 % of the vocal time of each vocalization type, and segments of the same bout, as well as vocalizations less than 1 s apart, always fell in the same set. The decoding target is a 32-band log-mel spectrogram of the microphone signal (0.5 to 10 kHz) in 5 ms bins, and the input is the spike count of every unit of the bird in the same bins. Similar to neural encoding, we used and compared causal decoders that use only past and present spikes, fitted separately for each bird: a linear filter reading the last 100 or 200 ms of activity of all units (a Wiener filter with a ridge penalty) and a recurrent network analogous to the encoding StateNet (9) with 64 hidden states and as many output units as spectrogram frequency bands to predict. Because vocalizations can be very stereotypical in certain datasets, we also considered a naive baseline that ignores spikes entirely and simply predicts the mean training spectrogram. While the naive baseline fails on test segments, the reconstructions from both the Wiener filter and the GRU recover well the timing of individual vocal elements and, in the example shown in Fig. 7D, part of their spectral structure such as frequency-modulated harmonics. We scored each test segment by reporting the Pearson correlation between decoded and true spectrograms computed for each frequency band and averaged over bands. On held-out segments, this correlation reaches 0.73 to 0.78 for the linear decoder and 0.77 to 0.84 for the GRU, which is higher in each bird, against 0.02 to 0.31 for the baseline (Fig. 7E). Therefore, we go beyond the simple reproduction of Yang and Long (63), as our `deepSTRF` library not only allows building accurate neural encoding models, but also decoding models from the activity of single-unit populations in vocalization-related areas. Beyond pitch and other simple acoustic features, the produced sound itself has rarely been reconstructed from single units of a vocal premotor or motor area. The closest precedents synthesize zebra finch song from the premotor nucleus HVC, mainly through the three parameters of a biomechanical model of the syrinx (65); in humans, intelligible speech has been synthesized from cortical surface and intracortical multi-unit recordings (66, 67).

## Discussion

We presented `deepSTRF`, a comprehensive library for fitting deep encoding models to populations of auditory neurons, fully integrated into the open-source machine-learning ecosystem (including PyPI, Read the Docs, GitHub, Hugging Face Hub, and Weights & Biases). To our knowledge, it also brings together the largest curated collection of auditory neural recordings assembled for encoding-model research, all in a standardized format. This enables every model to be trained and evaluated across datasets using the same procedures and metrics, ensuring direct comparability. With one protocol for all datasets, the best deep network, StateNet (9), predicted each of the 16 scored sets, from five species, better than linear and linear-nonlinear STRFs, confirming the potential of deep networks for this task. We found that no single architecture performed best across all datasets. Instead, different architectures emerged as “specialists” for different data domains, suggesting that our benchmark could help guide model selection in future studies. Our scaling experiments further showed that predictive accuracy increased steadily with the number of stimuli, whereas gains from increasing model size were much more limited. This suggests that data availability, rather than model capacity, is the main limiting factor, as recently reported for models of the mouse visual cortex trained on millions of neurons (55). A central feature of `deepSTRF` is its ability to seamlessly combine datasets, as demonstrated by fitting a single model jointly to recordings from multiple preparations. This approach not only improved predictive accuracy on some datasets, but also placed the modeled neurons within a shared encoding space, enabling direct comparisons across datasets and the inference of properties such as spike width where these were not measured. Swapping the inputs and outputs of the same models turned them into decoders, which reconstructed the pitch and the spectrogram of the vocalizations that budgerigars produce from the spiking activity of their vocal-motor cortex.

Finally, the diversity of our collection opens up new opportunities to compare auditory processing across species and recording modalities entirely *in silico*, by exposing models trained on different preparations to the same novel sounds. Such comparisons would be difficult, if not impossible, for any single laboratory to perform *in vivo*. Our cross-species analysis is one example: models of mouse and zebra finch auditory stations, trained on recordings made in different laboratories with different stimuli, reproduced the recorded gap between time-averaged and time-resolved codes, and could then be probed with identical sounds. Every new dataset adds populations that can be probed in this way, and an analysis written once, such as that of the readout vectors, can be run on every population of a joint model. Readouts pooled across laboratories could grow into a functional atlas of auditory neurons, which places neurons from different datasets in a common space and annotates them with properties measured in only some of them, such as spike width or cell type (51, 57). Model predictions nevertheless remain hypotheses: they hold for sounds within the range of the training data, and only as far as the models are accurate, as their slight underestimation of the gap reminds us. They are most useful for selecting the few experiments worth running *in vivo*, as in vision, where stimuli optimized on a model were then verified in the animal (50).

Visual neuroscience has already shown what shared resources brought to that field: `openretina` gathered the datasets and models of one system in a shared library similar to ours (18), benchmarks such as Brain-Score and Sensorium made models comparable (15), challenges like Sensorium made them better (17), and cores trained on the recordings of many animals now transfer to new animals and stimuli (51, 68). By contrast, no comparable resource has been available for auditory single-neuron recordings since the discontinuation of the Neural Prediction Challenge. NEMS, the closest work to `deepSTRF`, certainly fits deep encoding models to auditory spiking data (7), while naplib, Eelbrain and MNE-Python provide mature linear pipelines for continuous M/EEG and ECoG (20–22), but none of them combines a curated collection of datasets with a zoo of modern architectures, let alone on a PyTorch GPU backend (Table 1). By combining datasets that can be pooled, a modeling framework based on the core-readout paradigm, and shareable, reusable pretrained models, `deepSTRF` provides the building blocks for a foundation model of auditory single- and multi-unit activity. The joint models presented here represent a first step toward this goal. While our results were encouraging, we deem that more solid architectures and protocols for successfully mixing datasets across laboratories and species remain to be found. In this context, task-optimized networks trained on large collections of sounds are natural candidates for the shared core (69, 70).

`deepSTRF` derives much of its strength from its generality and modularity (Fig. 1), which also leave considerable room for future extensions. The decoders of budgerigar vocalizations read a motor area (Fig. 7), but the same models apply unchanged to the sensory datasets of the collection (Supplementary Code snippet S1), to reconstruct the sounds that the animals heard. Because decoders benefit from being trained jointly on multiple recording sessions (71), pooling datasets should improve their performance, just as it does for encoding models. Beyond spikes, the library already holds membrane potentials and calcium imaging, and we included scalp EEG (72–74) to show that a population-level, non-cellular signal also fits the same interface. Other recordings, such as local field potentials, electrocorticography or functional ultrasound imaging, would therefore only require new dataset classes. Models could also take behavioral variables as inputs, as is now common in vision (17, 75). Arousal, indexed by pupil size, and locomotion modulate auditory responses too (76– 78), and taking them into account is a way to explain more of the variability of these responses, and to model them in more ecological settings (79).

However, releasing scientific software is only the beginning, and many challenges remain for the future development of `deepSTRF`. Like any software library, it must keep pace with evolving dependencies, practices in the field, and users’ needs. We will maintain it accordingly, with continuous integration tests, versioned releases on PyPI and a public issue tracker on GitHub. The library is open to contributions of new datasets, models and pretrained checkpoints, allowing the collection to grow over time. We have also found that LLMs can substantially facilitate dataset integration by translating datasets from idiosyncratic formats into the standardized format used by `deepSTRF`, guided by our extensive documentation and guidelines. In vision, the openly shared “Visual Coding” experiments of the Allen Brain Observatory have been reused in over a hundred publications (14), and sharing auditory recordings with their stimuli in a common format such as Neurodata Without Borders (80) would make each of them far easier to integrate. Since accuracy grew faster with distinct sounds than with neurons, experiments intended for modeling would gain from presenting many distinct sounds, keeping repeats for a test subset to estimate the noise ceiling, as done by (24). Laboratories would also gain from sharing a common stimulus set, which would make their datasets directly comparable and easier to pool. More datasets per species, and not only better-shared ones, would also strengthen comparisons across species by separating the differences between species from those between laboratories, preparations or recording methods. By greatly facilitating the comparison of computational models across datasets and species, we hope that `deepSTRF` will bring the auditory and machine-learning communities together around the prediction of auditory neural responses as a well-defined problem in its own right.

## Materials and Methods

### Model architectures

The seven models of the benchmark span the main families of auditory encoding models, from the linear spectro-temporal receptive field (STRF), a weighting of the spectrogram over frequencies and recent time bins whose parameters all belong to single neurons, to deep networks whose parameters are mostly shared by the population. Except in L and LN, a core shared by all the neurons of a dataset computes features of the stimulus, and each neuron reads these features with its own weights (Library structure). All models are causal, predicting each time bin from the input up to that bin: the spectrogram, or the waveform for ICNet. Except the recurrent StateNet, all models see a fixed window of about the last 250 ms of input; WingertCNN keeps its published filter lengths in bins, which cover 240 ms at 10-ms bins but 120 ms at 5-ms bins. The models taken from earlier studies keep their published architecture, with the changes given below, and the width of every model with a shared core follows the amount of training data (Benchmark protocol; Supplementary Table S2). The readout of each neuron is linear, followed in LN, NRF, WingertCNN and the Transformer by a monotonic double exponential *f* (*x*) = *a* exp(−exp(−*e*^*k*^(*x* − *s*))) + *b* with per-neuron parameters (81). Its amplitude *a* and baseline *b* are kept positive, except for the membrane potentials and calcium signals, which can be negative (CRCNS-AC1 Wehr and Asari A1, Gosselin and Bagur two-photon).

### L and LN

The linear model (L) convolves the spectrogram with one STRF per neuron, over all frequency bands and the window, followed by a batch normalization per neuron, which reduces to a fixed scale and offset at inference, so that the model stays linear. The linear-nonlinear model (LN) adds the double exponential to the output of L. As in other works (7, 19, 48), the LN model is fitted in two stages (first the L fit, then its per-neuron output nonlinearity).

### NRF

The network receptive field (NRF) model (36) has one hidden layer of units, each with its own STRF, followed by a batch normalization and a tanh nonlinearity. Harper et al. (36) fitted one such network to each neuron; here the hidden units are shared by the population, as in Rançon et al. (8) and Rançon et al. (9). L, LN and NRF carry an L1 penalty on their spectro-temporal kernels, applied to each kernel as rescaled by the batch normalization that follows it, with a weight such that the penalty at initialization equals 1 % of the variance of the training responses.

### WingertCNN

The convolutional network of Wingert et al. (24), which follows the design of Pennington and David (7), stacks two blocks, each made of a linear mix of its input channels (the frequency bands, in the first block) followed by a causal temporal filter on each channel and a ReLU. A dense ReLU layer, applied at each time bin, then provides the features read by the neurons. On Gosselin ephys, where the double exponential of most neurons otherwise stops receiving gradient during training, a batch normalization per neuron precedes it, as in LN.

### Transformer

Following Rançon et al. (9), an attention layer (82) processes its sliding window of input as a sequence of tokens, one per time bin, each a linear projection of the spectrogram at that bin across all frequency bands. A learned positional embedding marks the position of each token in the window, and two encoder layers, in which four attention heads combine each token with every other according to learned weights, transform the tokens. The neurons read the mean of the output tokens (global average pooling).

### StateNet

StateNet (9) has no window: a recurrent layer carries the memory of the past. At each time bin, a locally connected layer, a convolution along frequency whose weights differ between frequency positions, maps the spectrogram onto *C* channels at 7 to 12 frequency positions, followed by a layer normalization (across channels, at each position and time bin) and a sigmoid; *C* sets the size of the model. A gated recurrent unit (83), with one state variable per channel and position, integrates these features over time, and the neurons read its state with no output nonlinearity, as in the original studies. The kernel and stride of the locally connected layer scale with the number of frequency bands *F* (stride *F/*12 rounded to the nearest integer, kernel twice the stride plus one), so that the encoder always has 7 to 12 frequency positions: the 34 bands of NS1 give a kernel of 7 bands and a stride of 3, as published, and the 80 bands of Downer a kernel of 15 and a stride of 7. On the 20-s sequences of the Wingert dataset, StateNet is trained on quarters of sequences, with its state reset at the start of each, and tested on whole sequences.

### ICNet

ICNet (46) reads the waveform at the sampling rate of each dataset. A bank of learnable band-pass filters (45), standardized on the mel scale and followed by a sign-preserving logarithmic compression, feeds five causal convolutions, whose strides together bring the sampling rate down to the time bin of the responses, and a bottleneck convolution, all six followed by a rectifying nonlinearity with a learned negative slope (PReLU). The neurons read the bottleneck through a softplus, or linearly for the signed signals that it cannot otherwise produce (Benchmark protocol). Three minor changes from the published model let it train more easily on every dataset. A layer normalization (LayerNorm) follows every convolution, since the level of the waveforms differs widely between datasets. The kernels are sized in milliseconds, with the duration ratios of the published layers, so that the whole encoder sees 250 ms of sound whatever the sampling rate and strides, whereas with the published kernels of 64 samples it would see from tens of milliseconds to over a second. Finally, the bottleneck, from which all the neurons are read, is four times wider relative to the convolutions than in the published model, which otherwise underfits the larger populations of the benchmark (test *cc*_norm_ 0.38 on NAT4 at the published width against 0.66 with the wider bottleneck during prototyping).

### Benchmark protocol

We detail below the pipeline that led us to train the benchmark models on our dataset curation (cf. Table 2). With as many as 15 benchmark sets, 7 model architectures, response signals of different natures (i.e., spike counts, membrane potentials, calcium fluorescence), in 5 species and across multiple areas, a full hyperparameter search for every pair of model and dataset is reasonably out of reach. We therefore rationalize the selection of data representation, architectural and optimization hyperparameters following coarse grids and general rules. As a result, the resulting scores may not reflect what can be achieved, in absolute terms, on each dataset, as a model particularly tuned to one dataset may well exceed them. However, they set a baseline, and the very purpose of this benchmark is instead to measure which architectures keep a high performance, and train stably, under a common recipe and on data they were not originally designed for.

#### Pooling populations within datasets

For each dataset, all areas are fitted jointly by one population model to be reported separately (e.g. NAT4 A1 and PEG) after. CRCNS-AA1 being a strict subset of AA2, its neurons are fitted in a shared model alongside AA2’s, but their scores are reported separately, to maintain comparison with previous work (9). To not mix signal types within a model, datasets that ship multiple recording techniques (e.g., Bagur: 2p and ephys) are fitted separately per technique.

#### Estimation/test splits

Where the original study of a given dataset defines an “official” test set, we keep it for consistency and draw one tenth of the remaining sounds for validation; otherwise, the stimuli are divided into training, validation and test sets in proportions 70/10/20 (see Supplementary Table S1). In others with no such predefined data split, very similar stimuli can appear more than once under different names: as gain-shifted copies (Gosselin), as fragments reused in longer sequences (CRCNS-AC1), as one recording stored under several file names (AA4) or as one song shared by two experiments (Le). We therefore group the stimuli that share audio into the same sets, stratified by stimulus class so that every split contains every class. In Gosselin, for instance, each natural clip and each pure tone was played at 50 and 70 dB, so the two levels of a sound form one group, and groups are drawn separately within each stimulus category of the release (pure tones, ramps, sweeps, noises, natural clips, etc.) so that training, validation and test each contain all categories.

Likewise, song R56 of one Le experiment is song nat8mk1 of the other, and all variants of this song, in both experiments, fall into the same set. The test set is the same for every model and seed, and the validation set is redrawn from the training pool for each of the five seeds.

#### Representations of stimuli and responses

Each dataset uses the waveform-to-spectrogram (wav2spec) transform of its original study where it is documented (e.g. the gammatone spectrogram of Le et al. (84), the log-mel spectrogram of Downer et al.) and a causal log spectrogram otherwise, at 5 or 10 ms per bin (see Supplementary Table S1), divided by one standard deviation computed on the training and validation stimuli without centering, so that zero keeps its meaning of silence, which matters for padding. Note that ICNet, being the only 1d-conv model, reads the raw waveform instead. For NS1, CRCNS-AA1, AA2, AA4, AC1 and Le, responses are smoothed by a Hann window of nominal width 21 ms (5 bins at 5 ms, 3 bins at 10 ms), as in previous models of these datasets (8, 9, 12), so that our scores can be compared with published ones; the other datasets are used as released. Calcium imaging samples the responses far more coarsely than electrophysiology, one frame every 43.5 ms (Gosselin) or 31.7 ms (Bagur). Run at this frame rate, the models would see only six to eight bins of their 250-ms input window. To avoid that and keep a finer temporal processing structure, every model therefore predicts at 5 ms (temporal resolution of the spectrograms), and its prediction is averaged over the duration of each frame before the loss, as the frame itself averages the activity. Neither frame period being a multiple of 5 ms, a bin that straddles two frames is split between them in proportion to its overlap with each.

#### Model scaling

To avoid an expensive grid search, we adopt a single model scaling recipe with discrete sizes (*tiers*) across datasets. Each training set is assigned a tier by the order of magnitude of its recorded data in neuron-hours, the duration of each sound times the number of neurons that heard it, summed over sounds: S below 10, M from 10 to 100, L from 100 to 1,000 and XL above 1000 (Supplementary Table S1). As can be consulted in Supplementary Table S2, each model has its published size at the tier of the dataset of its original paper, and its layer widths are multiplied by 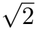 from one tier to the next while its depth is kept fixed, so that its parameter count roughly doubles (85). Model size thus grows with the amount of data, as prescribed by scaling studies of deep networks (86, 87), but far more slowly, since the accuracy of auditory encoding models has been previously shown to saturate at a few hundred parameters per neuron (7).

#### Optimization procedure

We train models with backpropagation through time (BPTT) to minimize the mean squared error (MSE) between predicted time series and PSTHs, except for ICNet, which keeps its Poisson loss (46) on all but the four datasets with signed responses (Wehr, Asari A1, Gosselin and Bagur two-photon), where its output is linear and fitted with the MSE, with AdamW (88) (learning rate 10^−3^, 4 × 10^−4^ for ICNet; weight decay 10^−4^) and a batch size that follows the number of training stimuli: 1 below 100, 16 up to 1000, 32 above. Training at the full learning rate is pursued until the raw correlation has not improved on the validation set for 25 consecutive epochs; the learning rate is then divided by 5 and training pursued until there is no further improvement over 25 more epochs. Once this early-stopping criterion triggers, the best-on-validation weights are finally tested. We evaluate test accuracy as the median *cc*_raw_ and *cc*_norm_ between prediction and PSTH (cf. next section for further details on the noise-corrected metric) over neurons, averaged over seeds, on the neurons with a non-flat test response. For AA4, Gosselin and Bagur, which ship every recorded neuron without an “official” selection, we keep those with a signal-to-noise ratio (11) above 0.01.

### Performance metrics

Predictions are evaluated against trial-averaged responses using the Pearson correlation coefficient and its noise-corrected counterpart, respectively noted *cc*_raw_ and *cc*_norm_. The latter normalizes the correlation by the maximum value attainable by a perfect model, given the neuron’s trial-to-trial variability (12, 13). We compute the *cc*_norm_ with the estimator of Schoppe et al. (13), adapted to the ragged structure of the datasets of Supplementary Table S1. Because of the very diverse experimental preparations in these datasets, test sounds may differ in duration and in number of repeats, some sounds may be presented only once, and a neuron may not hear every sound (cf. Fig. 2). We compute the correlation once over all the test sounds of a neuron, concatenated along the temporal dimension, so that each sound weighs in proportion to its duration, and the noise correction uses every repeat of every sound instead of cutting each sound to the smallest repeat count. For one neuron, let test sound *s* last *T*_*s*_ time bins and be presented *R*_*s*_ times, with single-trial responses *y*_*s,r*_(*t*), *r* = 1, …, *R*_*s*_, and trial average 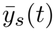, and let *ŷ* and 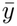 denote the prediction and the trial-averaged response (PSTH) concatenated over the *W* = ∑_*s*_ *T*_*s*_ bins of all test sounds. All variances and covariances remove one degree of freedom, and

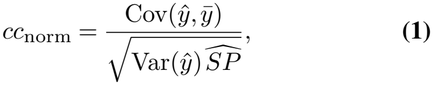

where 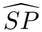 estimates the signal power, the variance of the noise-free response, over the same concatenated bins. Within one sound, the signal power is estimated from that sound’s own repeats (11, 13), with Var_*t*_ the variance over the time bins of the sound and ⟨·⟩_*r*_ the average over its repeats,

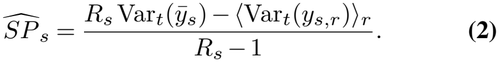

Splitting the variance over the concatenated bins into within- and between-sound parts (Eq. (4)), replacing the first part by Eq. (2) and removing from the second the part due to trial-to-trial noise gives:

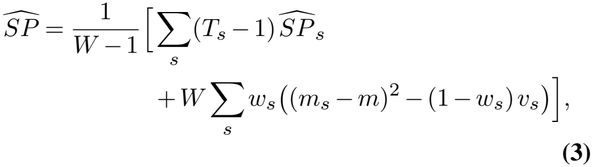

with *m*_*s*_ the sound means, *w*_*s*_ = *T*_*s*_*/W* the weight of sound *s* (its share of the concatenated bins), *m* = ∑_*s*_ *w*_*s*_*m*_*s*_ the grand mean of the trial-averaged response, and 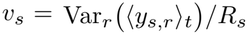 the noise variance of *m*_*s*_. Sounds presented once enter the correlation but not 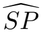, which is computed over the sounds with at least two repeats. 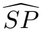 is thus an unbiased estimate of the signal power of the repeated sounds, for any combination of their durations and repeat counts (see Supplementary Note 3), although *cc*_norm_, a ratio, is not, and it can exceed one through estimation noise.

We wanted our metric to give a lower bound of model performances, so we set *cc*_norm_ = *cc*_raw_ for neurons with no sounds presented more than once (i.e., *R*_max_ = 1). Similarly, when 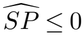, which happens for neurons without a measurable stimulus-driven response, we use the same convention to avoid undefined *cc*_norm_. Finally, a constant prediction, whose correlation is undefined, is scored zero.

When every sound has the same number of repeats, Eq. (3) coincides in expectation with the signal-power estimate of Schoppe et al. (13) applied to the concatenated responses, and Eq. (1) is otherwise identical to their *cc*_norm_ (see derivation in Supplementary Note 3). It also estimates the same quantity as the noise-corrected correlation of the Neural Encoding Model System (NEMS) (19), 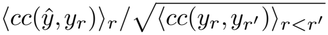, where *y*_*r*_ is trial *r* concatenated over the sounds and *cc* the Pearson correlation, which works with correlations between trials instead of variances. NEMS, however, takes a rectangular array of trials, so a ragged recording must first be cut to the smallest repeat count of the neuron. In practice, this costs little on the benchmark test sets, which usually have more repeats than their respective training/validation sets: the median neuron keeps at least 81 % of its trials on every dataset, and for StateNet on AA2 the two estimates differ by only 0.003 (median absolute difference over neurons). However, over complete recordings, which pair many sounds presented once with a few presented many times, the same truncation would discard most trials (61 % on NAT4, 62 % on Espejo and Wingert, 87 % on Downer), which hurts for noisy neurons especially. As a stability fix, NEMS floors its denominator at 0.01 for low-SNR neurons, which shrinks its estimate toward zero instead of correcting it. Our estimator avoids this and uses every trial of every sound, so it applies unchanged to complete recordings and to analyzes that use every trial, such as cross-validation over all stimuli, while agreeing in expectation with that of Schoppe et al. (13) on regular designs (deepSTRF `metrics.normalized_corrcoef`).

### Joint training on multiple datasets

We describe here our recipe to train a single model on several datasets at a time. We select the ICNet architecture (46) for ferrets and StateNet (9) for ZFs, because they are respectively the best on these species, from our Benchmark results.

As described in the *Library structure* section, the neurons and stimuli of different datasets are considered mutually exclusive and their union has a block-diagonal structure (illustrated in Fig. 2), meaning that the responses of a neuron to the stimuli of the other datasets are therefore missing and do not enter the loss. The shared core thus sees the stimuli of all the datasets, whereas the readout of each neuron learns only from the stimuli that this neuron was actually presented.

Importantly, to minimize discrepancies between concatenated datasets and to allow joint models to learn useful features that can serve all neurons regardless of their provenance, they must share the same input/output format representation. The datasets within each species were therefore brought to a common ground as follows:

- in ferrets, the NS1 waveforms are resampled from 48.8 kHz down to the 44.1 kHz rate of NAT4, Espejo and Wingert, and each waveform is divided by its peak absolute value so that they share a common scale. In particular, the 1 s NAT4 sounds are the first second of the 5 s Espejo sounds, so each is divided by the peak of its Espejo sound, which makes the shared second exactly the same signal in both datasets. Wingert’s long sequences (20–22 s) are cut into consecutive non-overlapping 5-s segments, thus better matching the duration of the other datasets.
- in zebra finches, StateNet reads spectrograms using the same wav2spec transform as AA2 in our benchmark: waveforms at 32 kHz, a 32-band mel spectrogram from 0 to 16 kHz in 5-ms bins, cube-root compression, and division by the standard deviation of the AA2 training and validation inputs; AA4 and Le 2025 inputs are recomputed in this format. The three laboratories played their songs at 70 to 75 dB SPL but stored their stimuli at different digital levels, so all the waveforms of AA4, and all those of Le 2025, are multiplied by one level gain that brings the median RMS of the dataset’s unmodified songs to that of the AA2 songs. This way, datasets roughly match their sound level and keep the relative levels of the stimuli within them.
- the responses of each neuron are divided by their standard deviation over the single-trial bins of the training and validation sounds, without centring, so that datasets recorded in different units and at different rates enter the loss on a common scale.

Unless stated otherwise, training follows the benchmark protocol’s choices in hyperparameters and data splits. As a result, the ferret ICNet gets the XL size tier with batches of 16 sounds (or 32 when Wingert is included), and the ZF StateNet inherits the M tier. The ferret single-dataset models are at the L tier, except Wingert at XL. Sounds present in several datasets (typically from the same lab: e.g. LBHB, Theunissen Lab) are identified by comparing waveforms and filenames and placed in the same data split for each dataset. In practice, NAT4 training and validation sounds, being shorter versions of Espejo’s, follow the latter. “Official” test sets are unaffected and remain the same across seeds. Neither NS1 nor Le shares any sounds with its companions.

As seen in Fig. 4C, datasets can be extremely imbalanced in the number of stimuli and neurons that they bring, causing the bigger ones to be more represented and trained on (i.e., in batches and in the loss) than the others. With that in mind, we shuffle the training sounds of all datasets together, and compose mixed batches so that each dataset is sampled in proportion to its number of training sounds, and that an epoch still has the same meaning of “going through each stimulus once”. Learning-rate decay, early stopping and the choice of the best weights follow the raw correlation on the validation set averaged over *all* the neurons of the model, so that each dataset weighs in proportion to its number of neurons. Each dataset is scored on its own test set as in the benchmark and compared with a model trained on that dataset alone, with the same inputs, response scaling, split and seed.

#### Pretraining and fine-tuning

For pretraining, we use the core of the model trained independently on the largest dataset for each species: ICNet trained on Wingert (XL) for ferrets, and StateNet trained on AA4 in the AA2 format (M) for zebra finches. For each seed, the corresponding pretrained core is used to initialize the joint model, while new readouts for the target datasets are standardized as in the benchmark protocol. In the “full fine-tuning” condition, all parameters train, the core at one tenth of the benchmark learning rate and the readouts at the benchmark rate. In the “frozen core” condition, only the readouts train, and the core is kept in evaluation mode.

### Readout vector analyzes

These analyzes use one seed of the joint ICNet model trained on all four ferret datasets (NS1, NAT4, Espejo, and Wingert). Following the “core-readout paradigm” (7, 27, 51), its prediction for neuron *n* at time *t* is 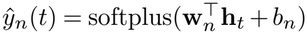, where **h**_*t*_ ∈ ℝ^256^ is the output of the shared core, **w**_*n*_ the readout vector and *b*_*n*_ the corresponding bias, which mostly reflects the firing rate (Spearman *ρ* = 0.87 with log rate) and is shown separately (see Supplementary Fig. S1).

#### UMAP embedding

The map of Fig. 5 is a two-dimensional UMAP embedding (59) of the readout vectors, one point per neuron, computed with the cosine metric, 15 neighbors (the default) and a minimum distance of 0.3 as a display choice. The cosine metric compares readout vectors by their direction, that is, the mix of core features that drives each neuron, and ignores their norm, which acts as a gain on that drive relative to the bias *b*_*n*_.

#### Estimation of neuronal response properties

To relate the organization of the map to the response properties of the neurons, we compute a few of these properties, some from the recordings themselves (e.g., *firing rate*), others from their linear STRF as detailed below. Here, the STRFs are obtained from a ridge estimate of the normalized reverse correlation (29): the PSTH in 10-ms bins is regressed on the spectrogram at lags 0 to 240 ms, with the ridge penalty chosen per neuron on validation sounds. The wav2spec transform is the 32-band cochleagram of the Wingert release (10) (gammatone filters with center frequencies from 0.2 to 17.7 kHz on an ERB scale, 10-ms frames), divided by the maximum over the dataset and compressed as log(1 + 10*x*). Sounds are split as for the joint model, with three redraws in the train/val sets and test sounds left out; the three resulting STRFs are averaged. Within each STRF, we keep the bins (frequency × lag) whose absolute deviation from the mean is at least three times the standard deviation of its bins; a kept bin is *excitatory* if its deviation is positive and *suppressive* otherwise. This allows us to extract the following properties:

- *best frequency (BF)* and *latency*: taken as coordinates of the center of mass of the kept bins regardless of their sign, weighted by their absolute deviation, on the logarithm of the band center frequencies and on the lags. A STRF without any kept bin has no defined best frequency or latency.
- *excitation/suppression balance*: defined as (*E* − *I*)*/*(*E* + *I*), where *E* and *I* are the summed absolute deviations of the excitatory and suppressive kept bins (+1 when none is suppressive, −1 when none is excitatory). A STRF without any kept bin has no defined balance.
- *SNR, response timescale, and responses to sound onsets and offsets*: the first follows the definition of Sahani and Linden (11) computed on the stimuli with at least two repeats, while the other two are defined in Supplementary Note 4.

The “smoothness” of these properties on the map is then summarized by the Spearman correlation between the value of each neuron and the mean value of its 15 nearest neighbors on the map.

#### Label decoding

We use several labels that come from the respective dataset releases:

- *spike width* (Wingert only): a neuron is classified *narrow-spiking* when its spike width is below 0.35 ms (16.6 % of the population)
- *penetration depth* (Wingert, NS1): in Wingert it is measured relative to the L3/4 boundary (positive: deeper, negative: shallower), identified by current source density. NS1 provides a depth in µm, whose reference is not documented (113 neurons with a non-negative depth).
- *area* (Wingert, NAT4): both datasets give the area of each neuron, A1 or PEG (Wingert: 2,128 and 746 neurons; NAT4: 777 and 339). Espejo and NS1 were recorded in A1 only.

Each label is decoded from the readout vectors by *k*-nearest-neighbors (*k*NN) in cosine distance: for a held-out neuron, the decoder averages the labels of its *k* nearest training neurons, each weighted by the inverse of its distance, which gives a class probability and a predicted depth. Within Wingert, decoders are scored by cross-validation under three separate schemes each partitioning the population into folds: at random (ten folds), by recording site (ten folds over the 65 sites), or by animal (four folds, one per animal). Each neuron is predicted once, by the decoder of the fold that holds it out, and the score is computed over the predictions of all neurons.

Within the training neurons of each outer fold, *k* is chosen among 5, 15, 40 and 100 by an inner five-fold cross-validation, whose folds are random sets of neurons in the first scheme and whole recording sites in the other two. To test whether the readout vectors carry more than how strongly and how reliably a neuron fires, each label is also decoded by a control decoder from the log firing rate and log SNR of each neuron, with the same *k*NN procedure and the Euclidean distance. Here, a neighboring neuron without an SNR (due to being presented single stimulus repeats only) is given the median of its dataset. The predictions of categorical labels are scored by the area under the ROC curve (AUC) and depth by the Spearman correlation between predicted and measured depth. For transfer, the *k*NN decoders are first fitted on all Wingert neurons, with *k* chosen by five-fold cross-validation grouped by site. The fraction of narrow-spiking neurons in NAT4, Espejo and NS1 is the mean probability predicted by the transfer decoder. To check whether this estimate is robust and does not depend on the decoder, we also use an L2-regularized logistic regression on the readout vectors. The agreement between both decoders is defined as the fraction of neurons they classify alike at a probability of 0.5, with Cohen’s *κ*. We compute 95 % confidence intervals from 2,000 bootstrap resamples of the recording sites (for NS1, its 29 recording sessions).

### Time-averaged and time-resolved codes

Following a methodology similar to Bagur et al. (54), we compare two codes of the same population responses to a sound: a *time-averaged* code (the vector of the neurons’ mean responses) and a *time-resolved* code (the concatenation of their responses over time bins). Each code gives a matrix of similarities between responses evoked by probe stimuli, and the *“gap”* is the mean similarity between distinct sounds in the time-averaged matrix minus that in the time-resolved matrix. We first check the gaps obtained from model predictions on held-out sounds against those of the corresponding ground-truth recordings. We then predict the gaps for synthetic sounds that differ only in spectrum, which a time-averaged code can tell apart, only in time course, which it can hardly tell apart, or in both. How much timing a time-resolved code carries depends on the timescale over which the population integrates sound, so we finally measure this timescale with temporally transformed natural sounds following paradigms similar paradigms to those of Norman-Haignere et al. (61) and Lerner et al. (62).

All analyzes use the benchmark StateNet models, one per dataset and recording method, each trained with five seeds. A population is the set of neurons of one area in one model, and its response is the mean of the predictions of the five seeds. In the mouse, the populations come from Bagur et al. (54) (electrophysiology: IC, 442 neurons, and TH, 484; two-photon imaging: IC, 5,936, TH, 3,969, and AC, 19,414) and from Gosselin et al. (53) (electrophysiology: CN and IC; two-photon: AC). Since most neurons of Gosselin et al. (53) carry almost no stimulus-driven signal, we keep only those with a signal-to-noise ratio (11) of at least 0.01 (CN 338 of 1,421, IC 174 of 551, AC 2,988 of 4,217). In the zebra finch, the neurons of AA2 (40) are pooled into four areas, or stations, of the ascending pathway: MLd (136 neurons), OV (59), Field L (186) and CM (36).

The synthetic and natural sound probes described below are in no model’s training or validation set. Each is generated as a pressure waveform at 65 dB SPL, placed in the trial structure of Bagur et al. (54) (0.5 s of silence, the sound, and silence up to 1.5 s), converted to the waveform units of each dataset with its calibration (for AA2, which has none, assuming that its songs were played at 70 dB SPL), and passed through the front-end of that dataset.

– The *synthetic sounds* form three families of 32 sounds of 500 ms, confined to three octaves: 4 to 32 kHz for the mouse and, with all frequencies divided by four, 1 to 8 kHz for the finch.
– The *spectral family* differs only in spectrum, with flat envelopes: tones, one-third-octave and one-octave pink-noise bands at evenly spaced positions along the frequency axis.
– The *temporal family* differs only in time course, on independent tokens of pink noise covering the whole band: sinusoidal amplitude modulations at 2 to 64 Hz, damped or ramped envelopes repeating every 100 ms, single 50-ms gaps, regular (4 to 32 Hz) and irregular trains of 10-ms bursts, and level ramps up or down over 50 to 500 ms.
– The *mixed family* differs in both: each sound has three to seven elements, drawn among tone pips, one-third-octave noise bursts and logarithmic frequency sweeps, each 20 to 200 ms long, at random onsets, frequencies and levels (±10 dB).
– The *natural sounds* are the same waveforms for both species: 100 excerpts of environmental and insect sounds taken from ESC-50 (89) and InsectSet459 (90). They have a duration of 750 ms and at least 80 % of their power between 2 and 8 kHz, a range of frequencies covered by the inputs of both species, and were band-pass filtered to that range. Each excerpt is shuffled, by cutting it into segments of 10 to 375 ms played in a random order, and changed in tempo by factors of ×0.25 to ×4 with a phase vocoder that keeps the pitch; a tempo change plays a correspondingly longer or shorter stretch of the recording, so that every version lasts 750 ms.

#### Codes and gap

As in Bagur et al. (54), responses are taken over the sound and the silence that follows it, up to 750 ms after onset, relative to the spontaneous activity of each neuron, measured before the sound or, for the AA2 recordings, which often begin at the song onset, from 0.5 s after the song ends, outside the analysis window. The electrophysiology trials of Gosselin et al. (53) end 700 ms after onset, which ends their window. The two-photon traces were released already baseline-corrected, and the 5-ms predictions of the two-photon models are averaged over each imaging frame. Similarities are Pearson correlations, computed within each set of sounds: each synthetic family, and the held-out sounds of each dataset. Since recorded responses, unlike model predictions, which are deterministic, carry trial noise, the recordings are compared with the noise-corrected estimator of Bagur et al. (54), which correlates the responses to two sounds across different trials. As a reference for the gap carried by the sounds themselves, the same measures are computed on the model inputs, with each frequency band taken as a neuron. Intervals are 95 % percentile intervals of a two-factor bootstrap (91) over sounds and neurons, with 1,000 resamples.

#### Check against recordings

For the five populations of Bagur et al. (54), the held-out sounds are the 18 of the 29 test sounds of the benchmark split that pass the reliability criterion of Bagur et al. (54) in all five populations; for the three populations of Gosselin et al. (53), they are the 46 of its 52 test sounds that pass the same criterion in all three; for the zebra finch, they are the test songs of the AA2 benchmark split. Since the AA2 neurons were recorded in separate sessions with different songs, the gap of a finch station is averaged over groups of its neurons that heard the same songs.

#### Integration windows

Since the time-resolved code compares bins at the same time, any change in timing lowers the similarity of a transformed excerpt to its original, even when the response follows the transformed sound. We therefore compare the response to a transformed excerpt with the response to the original passed through the same time map, permuted for shuffles and rescaled for tempo changes, as in segment-aligned (61) and time-rescaled (62) comparisons, with a response lag fitted per population (Supplementary Table S3). This aligned similarity is normalized so that 1 is the similarity of the original to itself and 0 the mean similarity to the other excerpts. This analysis is restricted to electrophysiology, since imaging frames are longer than the shortest segments. The integration window of a population is the segment length at which the mean normalized similarity first falls to 0.5 as segments shorten, and its tempo limits are the factors at which it falls to 0.5 when the sound is sped up or slowed down.

## Code and data availability

`deepSTRF` is open-source under the GNU General Public License (version 3 or later). The current release is **version 0.1.2**, installable from PyPI with `pip install deepSTRF`. Source code, issue tracker, and contribution guidelines live on GitHub at https://github.com/urancon/deepSTRF. Full documentation, including API reference and executable example notebooks, is hosted at https://deepstrf.readthedocs.io. All datasets bundled with `deepSTRF` are publicly available from their original repositories (OSF, Zenodo, CRCNS, Figshare, DRUM) and were used in accordance with their respective licenses and terms of use.

Models were prototyped on an Apple M5 Pro (PyTorch MPS backend). The benchmark itself, consisting of 525 fits (15 benchmark sets × 7 models × 5 seeds), took about 700 hours of training in total, mostly on single NVIDIA A100 GPUs, of which runs including the large-scale Wingert dataset account for 70%. The best pretrained model checkpoints are published on the Hugging Face Hub at https://huggingface.co/deepSTRF under a CC BY 4.0 license. The configuration, training curves and per-neuron test scores of all 525 runs are on Weights & Biases (https://wandb.ai/deepstrf-benchmark/benchmark).

We also provide the code and scripts for the replication of the experimental results at https://github.com/urancon/deepSTRF-paper.

## AI use statement

The development of `deepSTRF` initially started as a companion repository for our previous papers (8, 9). Its core concepts, data structure and initial datasets were developed manually between 2023 and early 2026. From March 2026 onwards, we used agentic AI tools (Claude Code by Anthropic, using Opus 4.5–5.5) to help turn this repository into a full-fledged library. AI assistance was used throughout the development process, including the design of the software architecture, API harmonization, debugging, testing, continuous integration, documentation and integration with external services. It also helped us integrate additional datasets and models, under our supervision.

A particularly useful application was adapting datasets from different sources to the standardized `deepSTRF` format. Together with the documentation and guidelines we developed, AI assistance substantially reduced the time required for this otherwise tedious task.

For the present study, AI tools were also used to assist with experiment management, data analysis, visualization and plotting. They were used to a more limited extent in preparing the manuscript, including editing text, preparing tables and LaTeX, and arranging figures.

All AI-generated contributions were reviewed by the authors. We take full responsibility for the software, experimental procedures, analyzes and content of this manuscript.

## Acknowledgements / Funding

We are deeply grateful to the experimenters who recorded the datasets used in this work and made them publicly available. This study was supported by a grant from the Agence Nationale de la Recherche (ANR-21-CE28-0021, ANR PRC ReViS-MD), a FLAG-ERA grant (Joint Transnational Call 2019, project DOMINO), both awarded to BRC, and by the European Research Council (ERC) under the European Union’s Horizon Europe research and innovation programme (grant agreement No. 101171526), awarded to FHS.

## Supplementary Note 1: Other toolkits: features and sources

The entries of Table 1 were checked against the public repositories and documentation of each toolkit in November 2026.

**[STRFlab](https://github.com/theunissenlab/strflab)** (29). STRFlab (v1.45, 2010) succeeds STRFPak (v5.3, 2008); both were developed by the Theunissen and Gallant laboratories at UC Berkeley, and their original websites being offline, both are now distributed from the GitHub organisation of the Theunissen laboratory. Written in MATLAB, STRFlab fits one neuron at a time, on the CPU, by a ridge-like direct fit or by gradient descent with early stopping, with cross-validation, jackknife and bootstrap resampling. The released models are linear STRFs and a two-layer perceptron, both with an optional output nonlinearity. Predictions are validated by their coherence with the response, compared with an upper bound set by trial-to-trial variability (12). The auditory tutorial uses the responses of one zebra finch neuron, also part of CRCNS-AA2 (92). No license is stated; it is distributed as an archive, not on PyPI.

**[MNE-Python](https://mne.tools/)** (22). `mne.decoding.ReceptiveField` fits linear (spectro-)temporal receptive fields to continuous M/EEG by ridge regression (`TimeDelayingRidge`). It runs on the CPU and scores models by correlation. Its STRF tutorial uses the `mtrf` speech–EEG dataset from `mne.datasets`. BSD-3 license, on PyPI.

**[Eelbrain](https://github.com/Eelbrain/Eelbrain)** (21). Eelbrain builds on MNE-Python to analyse M/EEG; it estimates temporal response functions by boosting, on the CPU, and scores them by correlation and proportion of explained variance. `eelbrain.datasets` provides the MNE sample data and simulated signals, and its TRF example downloads the Alice speech–EEG dataset (73, 74). BSD-3 license, on PyPI.

**naplib-python** (20). Designed for intracranial and scalp EEG, it fits linear models (`TRF`, `BandedTRF`) with scikit-learn, on the CPU, and `naplib.stats` provides correlations and statistical tests. It ships one simulated intracranial dataset and loaders for external formats (BIDS, NWB, EDF, among others). The dynamic STRF, the gradient of a model’s output with respect to its input (30), comes from the same group and is distributed as a separate package ([DSTRF](https://github.com/naplab/DSTRF)). MIT license, on PyPI.

**[NEMS](https://github.com/LBHB/NEMS)** (7, 19). NEMS was developed to model how sound is encoded in the brain of behaving mammals, chiefly from single- and multi-unit recordings in auditory cortex. Models are composed of layers (filters, channel weighting, static nonlinearities, 2-D convolutions, short-term plasticity, state dependence) and are fitted with SciPy or with TensorFlow, which can run on the GPU. `noise_corrected_r` computes a noise-corrected correlation, and models provide dynamic STRFs (`dstrf`). Datasets and fitted models are deposited per study on Zenodo, for instance the NAT4 data with several fitted `modelspec` files (37). GPLv3 license; installed from source (a 2022 pre-release is on PyPI as `PyNEMS`; the PyPI name `NEMS` belongs to an unrelated package).

**[openretina](https://github.com/open-retina/open-retina)** (18). Although it models the retina rather than the auditory system, and is therefore not in Table 1, `openretina` is the toolkit closest to deepSTRF in its aims and form. Built on PyTorch, it loads several public retina datasets, recorded by different laboratories in several species, into one format, trains on them a common family of models with a shared core and per-neuron readouts, distributes pretrained models, and provides tools to analyse trained models in silico, such as optimised stimuli. MIT license, on PyPI.

## Supplementary Note 2: Scaling of benchmark models

Each model of the benchmark is sized by the amount of data in the training set it is fitted to (Benchmark protocol). Supplementary Table S1 lists the 15 benchmark sets with their time bins, splits and sizes, grouped by their size tier. Supplementary Table S2 gives, for each model and tier, the width hyperparameters and the resulting number of parameters.

**Table S1.** Benchmark datasets, grouped by size tier. Each row is one dataset fitted by every model of the benchmark. Bin: time bin of the spectrogram and the responses; for two-photon imaging, the bin of the model followed by the imaging frame onto which its prediction is averaged. Bands: frequency bands of the spectrogram. *N*_fit_: neurons predicted by the models. *N*_score_: neurons over which the median score is taken, those with a non-flat test response and an SNR above 0.01 for datasets with no official selection of neuron population. Train / val / test: number of stimuli; the validation stimuli are redrawn from the training pool for each seed, with the same number. Sound: total duration of the distinct stimuli. Neuron-hours: sum over stimuli of the number of neurons that heard the stimulus times its duration (repeats not counted); the tier sets the width of every model, as specified in the Benchmark protocol section and Table S2. Species, brain areas, recording techniques, stimulus types and repeats are given in Table 2.

| **Dataset** | **Bin (ms)** | **Bands** | ***N*<sub>fit</sub>** | ***N*<sub>score</sub>** | **Train / val / test** | **Sound (min)** | **Neuron-hours** |
|---|---|---|---|---|---|---|---|
| *S* (<10 nrn·h) |  |  |  |  |  |  |  |
| AC1 Asari MGB | 10 | 53 | 13 | 13 | 18 / 2 / 6 | 2.0 | 0.1 |
| AC1 Asari A1 | 10 | 53 | 39 | 38 | 33 / 5 / 7 | 2.9 | 0.4 |
| AC1 Wehr | 10 | 53 | 25 | 24 | 33 / 4 / 14 | 20.0 | 2.0 |
| NS1 | 5 | 34 | 119 | 119 | 14 / 3 / 3 | 1.7 | 3.3 |
| *M* (10-100 nrn·h) |  |  |  |  |  |  |  |
| AA2 | 5 | 32 | 483 | 483 | 65 / 13 / 27 | 3.9 | 10.2 |
| Le 2025 (nat8b) | 10 | 50 | 445 | 444 | 76 / 10 / 10 | 1.6 | 11.8 |
| Bagur ephys | 5 | 31 | 926 | 503 | 98 / 13 / 29 | 3.5 | 54.0 |
| AA4 | 5 | 32 | 1344 | 1007 | 376 / 50 / 113 | 20.1 | 95.0 |
| *L* (100-1000 nrn·h) |  |  |  |  |  |  |  |
| Gosselin ephys | 5 | 31 | 1972 | 511 | 230 / 25 / 52 | 4.6 | 151.4 |
| Espejo 2019 | 10 | 18 | 540 | 540 | 599 / 66 / 21 | 57.9 | 175.7 |
| Downer 2025 | 10 | 80 | 561 | 561 | 703 / 78 / 21 | 26.7 | 246.2 |
| NAT4 | 10 | 18 | 1,116 | 1,083 | 517 / 58 / 18 | 14.8 | 275.5 |
| Gosselin 2p | 5 / 43.5 | 31 | 4,217 | 2,988 | 230 / 25 / 52 | 5.3 | 375.4 |
| *XL* (>1,000 nrn·h) |  |  |  |  |  |  |  |
| Bagur 2p | 5 / 31.7 | 31 | 29,319 | 19,569 | 98 / 13 / 29 | 3.5 | 1698.6 |
| Wingert 2026 | 10 | 32 | 2,874 | 2,874 | 4072 / 128 / 6 | 1407.0 | 2324.0 |
| Total |  |  | 43,993 |  |  |  | 5423.5 |

**Table S2.**
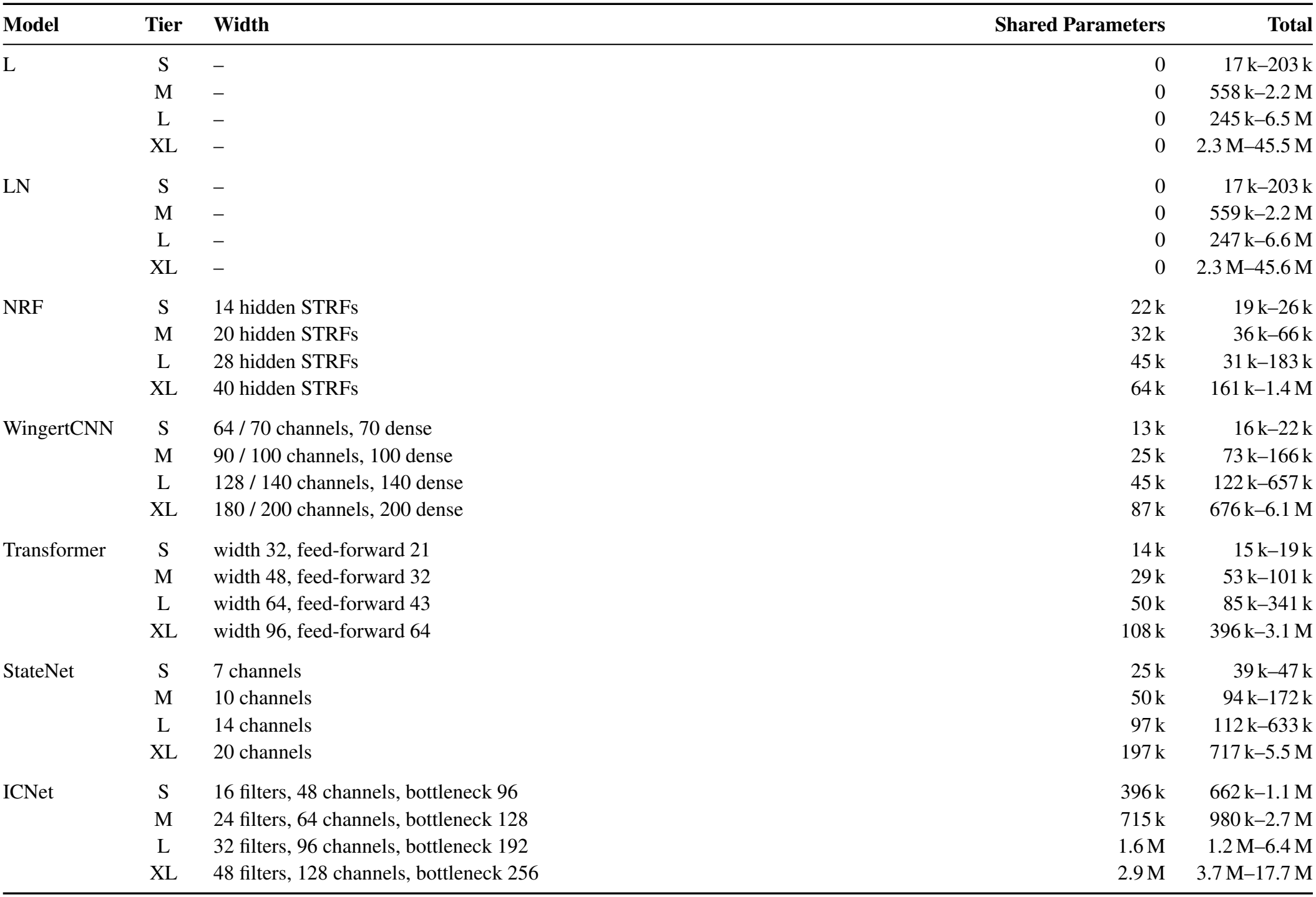
Model sizes per tier. All other hyperparameters are fixed across tiers. L and LN have one spectro-temporal kernel per neuron and therefore no shared parameters. WingertCNN has two convolutional blocks, whose channel numbers are given, followed by a dense layer; the Transformer has 2 layers of 4 heads; StateNet’s encoder kernel and stride follow the number of frequency bands (Methods), and its recurrent layer has the encoder’s output size; ICNet has 5 encoder layers. Shared Parameters: number of learnable parameters shared by all neurons, for a reference configuration (32 frequency bands at 5 ms with a 250-ms window; for ICNet, a 16-kHz waveform). Total: includes the readouts, and as a range over the training sets of the tier (Supplementary Table S1).

| **Model** | **Tier** | **Width** | **Shared Parameters** | **Total** |
|---|---|---|---|---|
| L | S | – | 0 | 17 k–203 k |
|  | M | – | 0 | 558 k–2.2 M |
|  | L | – | 0 | 245 k–6.5 M |
|  | XL | – | 0 | 2.3 M–45.5 M |
| LN | S | – | 0 | 17 k–203 k |
|  | M | – | 0 | 559 k–2.2 M |
|  | L | – | 0 | 247 k–6.6 M |
|  | XL | – | 0 | 2.3 M–45.6 M |
| NRF | S | 14 hidden STRFs | 22 k | 19 k–26 k |
|  | M | 20 hidden STRFs | 32 k | 36 k–66 k |
|  | L | 28 hidden STRFs | 45 k | 31 k–183 k |
|  | XL | 40 hidden STRFs | 64 k | 161 k–1.4 M |
| WingertCNN | S | 64 / 70 channels, 70 dense | 13 k | 16 k–22 k |
|  | M | 90 / 100 channels, 100 dense | 25 k | 73 k–166 k |
|  | L | 128 / 140 channels, 140 dense | 45 k | 122 k–657 k |
|  | XL | 180 / 200 channels, 200 dense | 87 k | 676 k–6.1 M |
| Transformer | S | width 32, feed-forward 21 | 14 k | 15 k–19 k |
|  | M | width 48, feed-forward 32 | 29 k | 53 k–101 k |
|  | L | width 64, feed-forward 43 | 50 k | 85 k–341 k |
|  | XL | width 96, feed-forward 64 | 108 k | 396 k–3.1 M |
| StateNet | S | 7 channels | 25 k | 39 k–47 k |
|  | M | 10 channels | 50 k | 94 k–172 k |
|  | L | 14 channels | 97 k | 112 k–633 k |
|  | XL | 20 channels | 197 k | 717 k–5.5 M |
| ICNet | S | 16 filters, 48 channels, bottleneck 96 | 396 k | 662 k–1.1 M |
|  | M | 24 filters, 64 channels, bottleneck 128 | 715 k | 980 k–2.7 M |
|  | L | 32 filters, 96 channels, bottleneck 192 | 1.6 M | 1.2 M–6.4 M |
|  | XL | 48 filters, 128 channels, bottleneck 256 | 2.9 M | 3.7 M–17.7 M |

## Supplementary Note 3: Derivations for the noise-corrected correlation over concatenated sounds

This appendix derives two important properties of the noise-corrected correlation *cc*_norm_ defined in Materials and Methods: its signal-power estimate 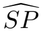 is unbiased and with equal repeat counts 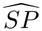 has the same expectation as the estimate of Schoppe et al. (13).

We write each single-trial response as *y*_*s,r*_(*t*) = *µ*_*s*_(*t*) + *ε*_*s,r*_(*t*), where *µ*_*s*_ is the noise-free response to sound *s* and the noise *ε*_*s,r*_ has zero mean and is independent between presentations (repeats). The signal power *SP* is the variance of *µ* over the *W* concatenated bins. Eq. (3) and both derivations rest on an exact identity: for any signal *z* concatenated over the sounds, with grand mean ⟨*z*⟩ = ∑_*s*_ *w*_*s*_⟨*z*_*s*_⟩_*t*_,

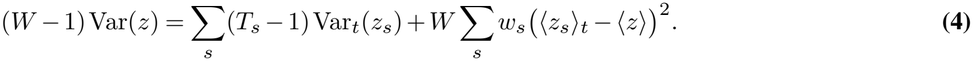

Applied to *z* = *µ*, Eq. (3) estimates the first sum with the 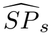, and the second with the spread of the sound means *m*_*s*_ minus its expected noise.

### Unbiasedness of 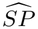

Within one sound, 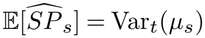. For the between-sound term, write *η*_*s,r*_ = ⟨*ε*_*s,r*_⟩_*t*_ for the time-averaged noise of one trial, and 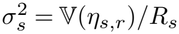, where V denotes the variance over noise realisations. The trial means ⟨*y*_*s,r*_⟩_*t*_ = ⟨*µ*_*s*_⟩_*t*_ + *η*_*s,r*_ are *R*_*s*_ independent draws, so their sample variance is unbiased for 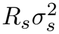 and

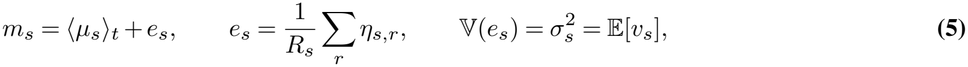

with the *e*_*s*_ independent between sounds and of zero mean. With *M* = ∑_*s*_ *w*_*s*_⟨*µ*_*s*_⟩_*t*_, the noise-free counterpart of *m*, and *ē* = ∑_*s*_ *w*_*s*_*e*_*s*_, we have *m* = *M* + *ē*, hence

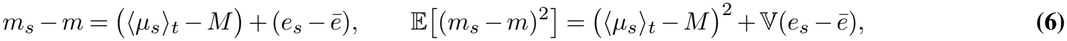

since the cross term has zero mean. Writing 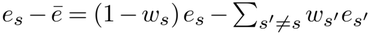, a sum of independent terms,

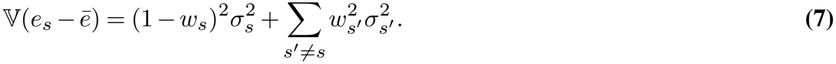

Weighting by *w*_*s*_ and summing over *s*, the second term contributes, using 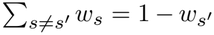, 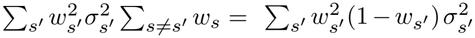, so that

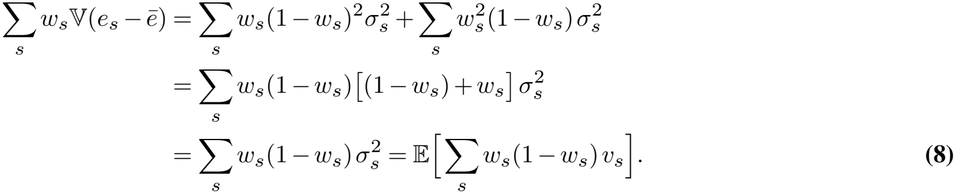

The noise correction of Eq. (3) therefore cancels this term in expectation:

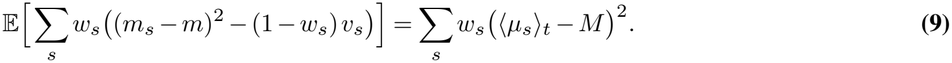

Taking the expectation of Eq. (3) term by term,

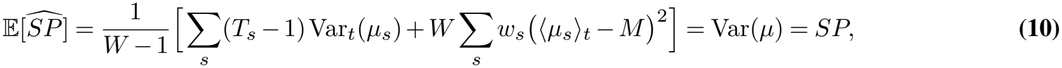

where the second equality is Eq. (4) applied to *z* = *µ*.

### Equivalence with Schoppe et al. (13) for equal repeat counts

When *R*_*s*_ = *R* for every sound, Schoppe et al. (13) concatenate trial *r* of every sound into one series *y*_*r*_ and estimate the signal power as

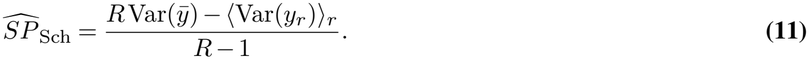

Eq. (4) splits both variances. The sound means of 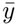 are the *m*_*s*_, with grand mean *m*; those of *y*_*r*_ are the trial means ⟨*y*_*s,r*_⟩_*t*_, with grand mean 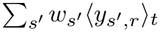, and we write their difference 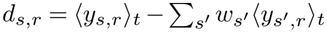. Then

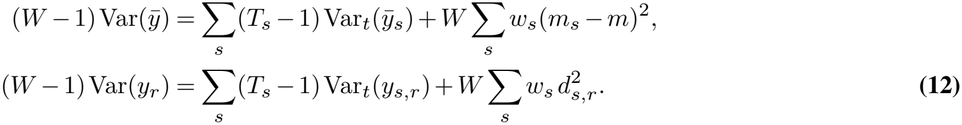

The within-sound parts combine, sound by sound, into 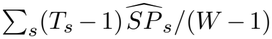 (Eq. (2) with *R*_*s*_ = *R*), as in Eq. (3). The between-sound part of 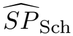 is

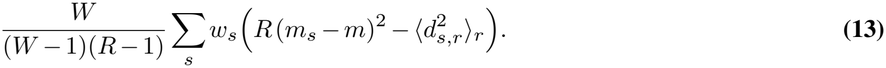

Since all sounds share the same repeat count, ⟨*d*_*s,r*_⟩_*r*_ = *m*_*s*_ − *m*, so 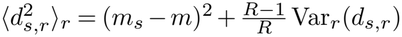 the bracket is then (*R* − 1)[(*m*_*s*_ − *m*)^2^ −Var_*r*_(*d*_*s,r*_)*/R*], and this part becomes

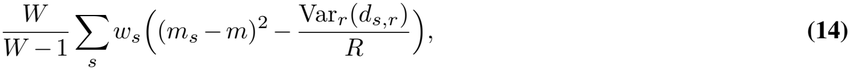

the between-sound part of Eq. (3) with Var_*r*_(*d*_*s,r*_)*/R* in place of (1 − *w*_*s*_) *v*_*s*_. Across trials, *d*_*s,r*_ varies only through 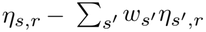, whose variance is *R* times that of *e*_*s*_ − *ē*, the average of these *R* independent terms, so by Eq. (8)

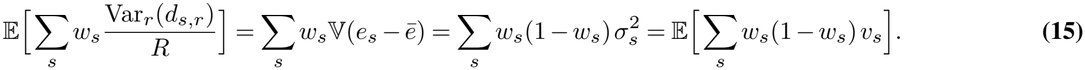

The two estimates thus differ only in how they estimate the noise of the between-sound term, and have the same expectation.

## Supplementary Note 4: Further properties on the readout map

Supplementary Fig. S1 colours the readout map of Fig. 5A by six further properties of the neurons: their SNR, the bias of their linear readout, the quality of their prediction by the joint ICNet, their response timescale, and their responses to sound onsets and offsets; the first three are defined in *Materials and Methods*, and the last three are computed from the recorded responses as follows.

The response timescale, in ms, is computed as the integral of the normalised autocorrelation function on the PSTH from the lag of its maximum to its first zero crossing; it is a model-free estimate of its decay time (93). Onset and offset responses are measured at broadband acoustic edges, detected on the 10-ms resolution spectrograms on which the STRFs are estimated.We define an onset as a moment when the sound becomes louder over a broad range of frequencies: at least a third of the bands are louder by 0.15 or more over the next 50 ms than over the previous 50 ms. Since neighbouring time bins usually pass this test together, only the bin with the largest increase, averaged over bands, within 50 ms on either side is kept, so that each rise in loudness counts only once. Sound offsets follow the same definition but with the opposing trend. For both types, only isolated events are used, with no other event of either type from 100 ms before to 80 ms after, so that the response to an event does not include the response to the next one. The onset (or offset) response of a neuron is the mean rate of its PSTH 10 to 80 ms after these events minus the mean rate over the 50 ms before, averaged over such events it heard and divided by its mean rate.

All six properties are organised on the map, to varying degrees, and generally to a lesser extent than those presented in the main text. We measure this with the same smoothness metric *ρ* as defined in Materials and Methods. The best frequency (*ρ* = 0.74) is somewhat smoother than the SNR (*ρ* = 0.69), whose low values gather in the lower left of the map. As expected, the readout bias (*ρ* = 0.67) closely follows the firing rate (cf. Fig. 5). Similarly, the prediction quality (*ρ* = 0.57) increases with the SNR (Spearman correlation of 0.51 across all neurons). The response timescale is shortest in NS1 (median 20 ms, against 54 to 93 ms), possibly due to the anesthetized state of the animals, but no other clear patterns seem to emerge from the map (*ρ* = 0.40). Finally, we do not see any clear structure emerge from the onset and offset maps, apart from the notable fact that they tend to oppose each other (Spearman correlation of −0.42 across all neurons).

**Fig. S1.**
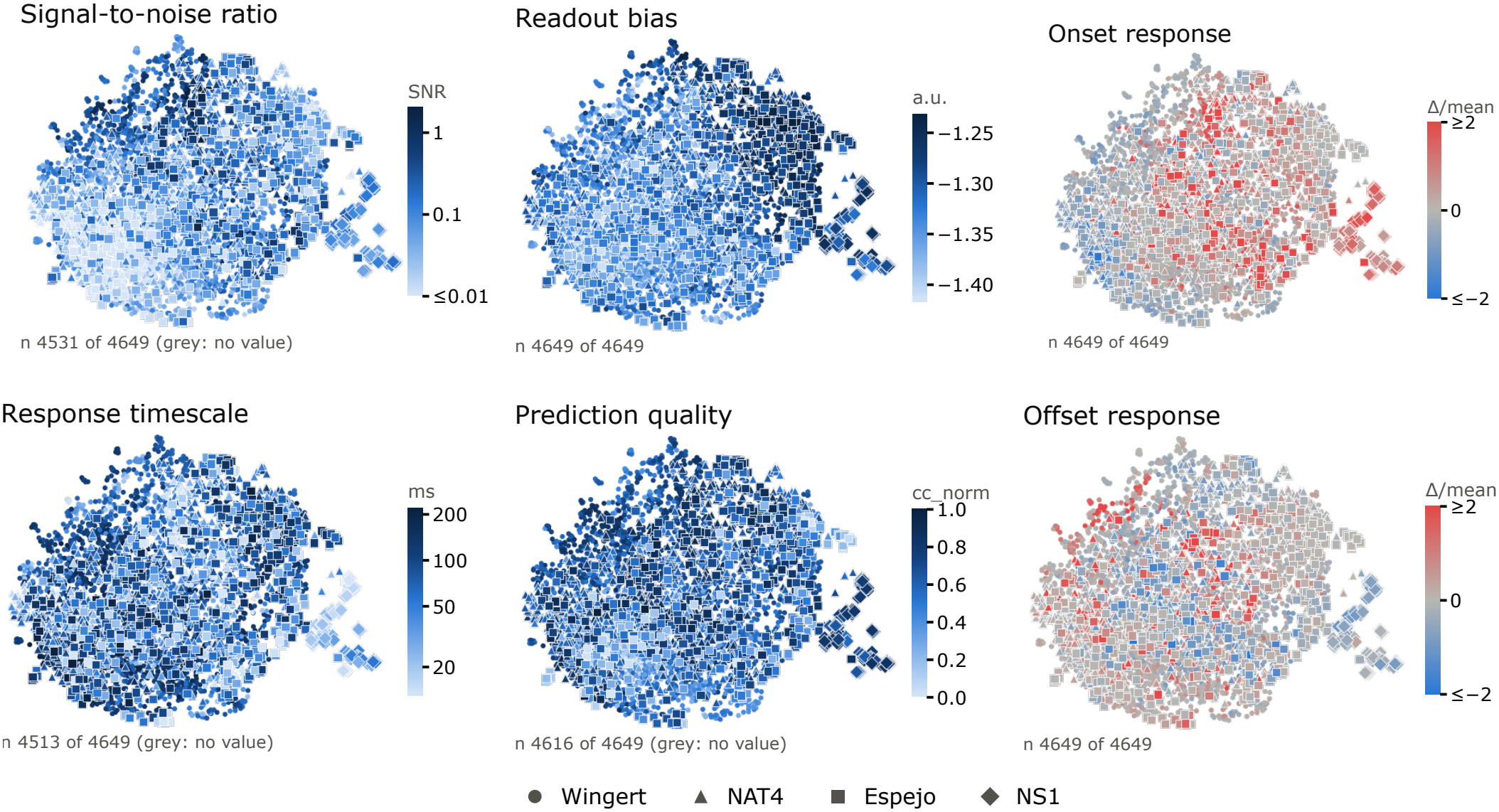
Further properties on the readout map. The map of Fig. 5A, with one marker per neuron, coloured by the SNR (11) (log scale, values below 0.01 at the bottom of the scale), the readout bias and prediction quality (test *cc*_norm_), the response timescale, and the onset and offset responses. Onset and offset responses are changes in rate after the event divided by the mean rate of the neuron. For better visibility, their colour scale (red: increase, blue: decrease) saturates at *±*2, beyond which lie only 4 % of the neurons.

## Supplementary Note 5: Time-averaged and time-resolved codes: additional checks and values

Supplementary Fig. S2 compares the gaps predicted by the models with the recorded gaps on held-out sounds, and Supplementary Table S3 gives the integration window and the tempo limits of every population, with their confidence intervals.

**Fig. S2.**
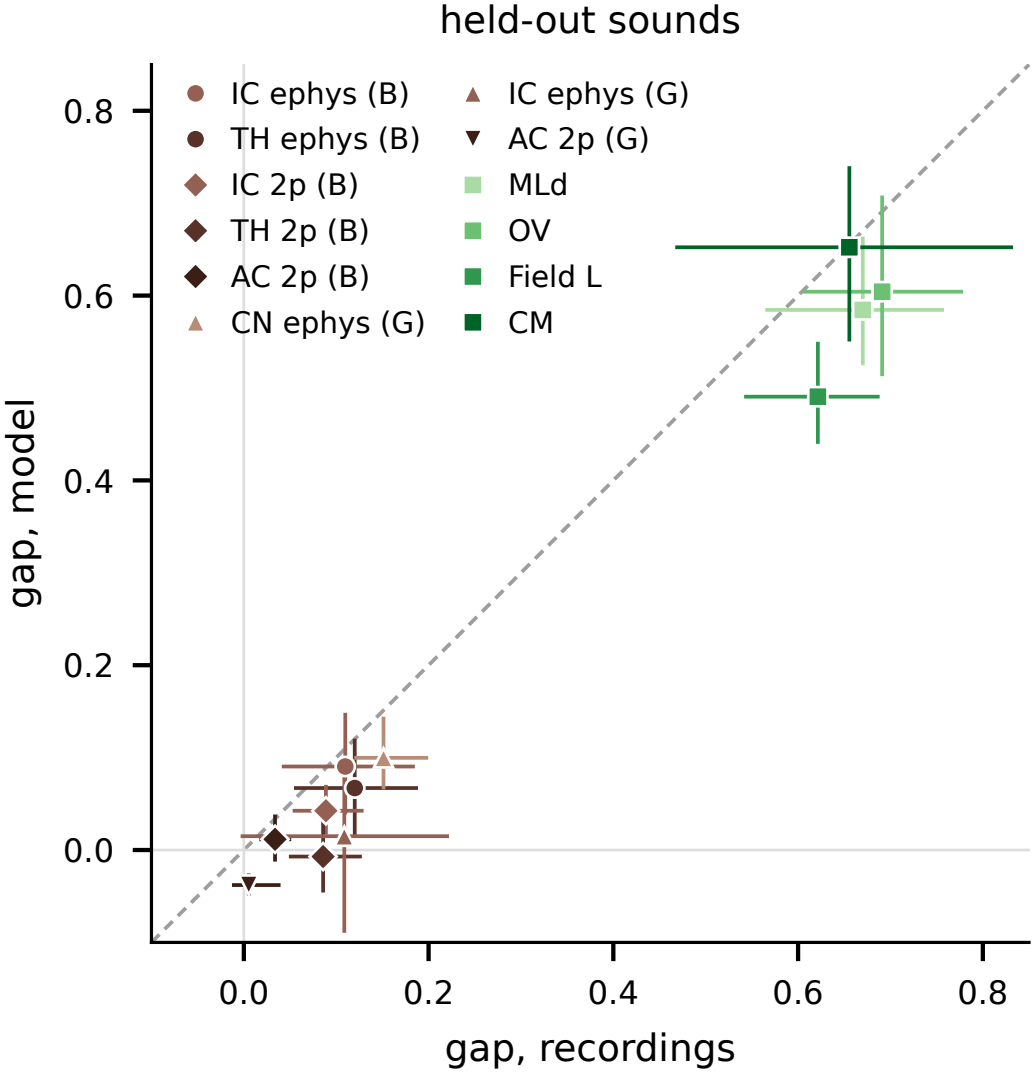
Validation of the model-based gaps. Recorded against predicted gap on held-out sounds: mouse, the 18 test sounds of Bagur et al. (54) and the test sounds of the two-photon data of Gosselin et al. (53) (triangle); zebra finch, test songs. 95 % two-factor intervals over sounds and neurons (1,000 resamples).

**Table S3.** Integration windows and tempo limits. Segment length and tempo factor at which the aligned time-resolved similarity falls to 0.5 (StateNet, 100 shared natural sounds), with 95 % two-factor intervals (1,000 resamples). Lag: response lag fitted per population. *<* or *>*: the similarity stays above 0.5 over the whole tested range (10 ms to 375 ms; *×*0.25 to *×*4); the percentage in parentheses is the share of resamples in which it also stays above 0.5.

| Species | Area | *N* | Lag (ms) | Integration window (ms) | Speed-up limit | Slow-down limit |
|---|---|---|---|---|---|---|
| Mouse | CN (G) | 338 | 15 | < 10 (74 %) | > ×4 (100 %) | < ×0.25 (100 %) |
|  | IC (G) | 174 | 30 | 31 [24, 42] | ×2.73 [2.09, 3.81] | < ×0.25 (74 %) |
|  | IC (B) | 442 | 40 | 43 [37, 54] | ×3.24 [2.85, 3.68] | < ×0.25 (99 %) |
|  | TH (B) | 484 | 40 | 64 [46, 112] | ×2.67 [2.38, 2.96] | < ×0.25 (55 %) |
| Finch | MLd | 136 | 20 | 32 [28, 40] | ×2.55 [2.22, 2.91] | < ×0.25 (100 %) |
|  | OV | 59 | 15 | 18 [12, 25] | > ×4 (77 %) | < ×0.25 (100 %) |
|  | Field L | 186 | 30 | 42 [34, 53] | ×2.60 [2.29, 3.00] | < ×0.25 (58 %) |
|  | CM | 36 | 35 | 66 [49, 94] | ×1.68 [1.47, 2.26] | ×0.42 [0.27, 0.51] |

## Supplementary Note 6: Encoding and decoding with the same API

Code snippet S1 shows how an encoding model and a decoding model are built from the same dataset and trained on the same batches; the decoders of budgerigar vocalizations in the main text (*Decoding vocalizations from budgerigar vocal-motor cortex*) are trained in this way.

**Code snippet S1.**
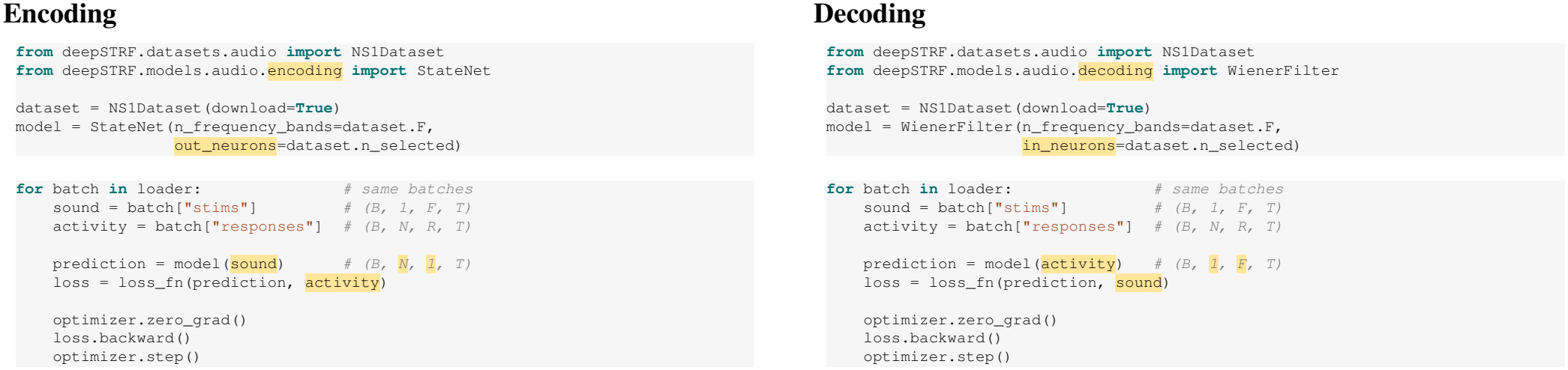
Encoding and decoding are almost interchangeable. An encoding model (left) and a decoding model (right) are built from the same dataset (top) and trained on the same batches of sounds and neural responses (bottom): the encoding model predicts the responses from the sound, and the decoding model predicts the sound from the responses. Words that differ between the two APIs are highlighted. Shapes: B, batch size; F, frequency bands; N, neurons; R, repeats of a stimulus; T, time bins; the axis of length 1 holds the single sound spectrogram channel or the response averaged over repeats (PSTH). `loss_fn` compares prediction and target on each predicted neuron (encoding) or frequency band (decoding).

## Footnotes

1 see http://neuralprediction.berkeley.edu, archived at https://web.archive.org/web/20070620010216/http://neuralprediction.berkeley.edu/

2 https://deepstrf.readthedocs.io

3 https://huggingface.co/deepSTRF

